# UniScFlow interprets raw reads to enable ambient-RNA-corrected cross-study atlases from public single-cell RNA-seq

**DOI:** 10.64898/2026.12.16.774425

**Authors:** Kazuto Tsukita, Akihiro Kikuya, Tomoyuki Taguchi, Kimitoshi Kimura, Takakuni Maki, Hodaka Yamakado, Ryosuke Takahashi, Riki Matsumoto

**Author notes:** **Corresponding author:** Kazuto Tsukita, MD, PhD, Full address: Department of Neurology, Graduate School of Medicine, Kyoto University, 54 Shogoin-Kawaharacho, Kyoto 606-8507, Japan.

## Abstract

Reprocessing public single-cell RNA-seq reads requires error-prone manual mapping decisions, while existing reprocessed resources lack many deposits and raw-droplet matrices for ambient-RNA removal. UniScFlow incorporates in-depth interpretation of raw reads, enabling one-command generation of verified raw and filtered matrices from accessions. Iteratively refined on 450 diverse projects, UniScFlow correctly handled all 130 independent projects and supports automatic mapping for widely used platforms. UniScFlow enabled an ambient-RNA-corrected 1.26-million-cell aging mouse brain atlas identifying 15,977 cross-study age-associated gene–cell-type pairs, including 5,404 in seven cell types underrepresented in a single-laboratory atlas, and revealing age-associated subtype shifts in border B cells and macrophages. The atlas provides cell-type-resolved maps of ambient-RNA contamination and single-cell–single-nucleus differences. Ambient-RNA correction removed 18% of pre-correction pairs, and the contamination patterns largely recurred in a UniScFlow-derived 2.61-million-nucleus human brain atlas. Furthermore, we release raw and filtered matrices for 73.0 million cells across 1,962 projects, substantially extending existing resources.

---

Single-cell and single-nucleus RNA-seq (sc/snRNA-seq) datasets are accumulating at an unprecedented rate in public repositories, notably the Gene Expression Omnibus (GEO), with associated raw reads archived in the Sequence Read Archive (SRA)^1–3^. Many deposits also include author-provided count matrices, offering a straightforward route to reanalysis. However, these matrices reflect study-specific genome builds, annotations, counting rules, filters and feature identifiers^4^. Therefore, uniform reprocessing against a common reference with consistent counting rules provides a more reliable basis for large-scale cross-study analyses^4,5^.

Yet raw sequencing data in public repositories are rarely ready for mapping as deposited, and preparing them for mapping often requires extensive manual interpretation by domain experts: FASTQ and BAM files may coexist, sample–run relationships can be complex, filenames may not identify barcode, unique molecular identifier (UMI), cDNA and index reads, and droplet-UMI and plate-based assays require different configurations^6^. Existing tools facilitate different stages of reprocessing: ffq, pysradb and nf-core/fetchngs retrieve metadata or raw files^7–9^; nf-core/scrnaseq and STARsolo process specified inputs^9,10^; and SRAgent–scRecounter combines AI-assisted metadata extraction with the selection of mapping parameters from predefined configurations^11^. However, none of these tools fully infers read roles from raw-file structure and sequence content without a predefined layout. Nor do they reliably separate gene-expression from companion libraries or state why a deposit cannot be mapped and what is required to proceed. Users must therefore manually assign read roles, specify barcode–UMI geometry, assess technical compatibility and select mapping strategies, risking undetected errors, particularly for deposits that depart from standard layouts.

Researchers can instead use precomputed matrices from public sc/snRNA-seq resources: scBaseCount provides uniformly reprocessed matrices from public experiments^11^, whereas CELLxGENE aggregates curated author-provided matrices^12^. Nevertheless, many deposits remain uncovered. A further, less widely recognized limitation is that these resources generally lack the unfiltered raw-droplet matrices needed for empty-droplet-based ambient-RNA estimation and removal^13,14^. Reliance on precomputed matrices can therefore limit dataset coverage and analytical flexibility.

To address these gaps, we developed UniScFlow, a one-command framework that automatically interprets raw reads to enable mapping directly from public accessions. UniScFlow interprets the raw reads themselves and cross-checks this evidence against repository metadata. It thereby identifies gene-expression inputs, excludes companion assays and determines mapping configurations for 10x Genomics^15^, Drop-seq^16^, Seq-Well^17^ and Smart-seq2^18^. For 21 further platform profiles, it reports the reasons for stopping and the steps required to proceed. Starting from explicit rules, we refined UniScFlow through iterative, regression-tested revision across 450 deliberately diverse projects, then froze the rules and validated them on 130 independent projects, all of which reached their expected endpoints.

Applying UniScFlow to 36 aging mouse brain studies, we constructed a uniformly processed atlas comprising 553 samples and 1.26 million cells. Using ambient-RNA-corrected counts, we identified cross-study aging signatures consistent with those in the independent, single-laboratory Allen aging mouse brain atlas^19^ and extended analyses to cell types underrepresented in that atlas, revealing marked age-associated shifts in brain-border B cells and macrophages. The resulting atlas also provides cell-type-resolved maps of ambient-RNA contamination and single-cell–single-nucleus differences. We further constructed a second UniScFlow-derived atlas comprising 531 libraries and 2.61 million nuclei from 11 human brain single-nucleus studies and found that these contamination patterns were largely conserved in humans. Finally, as a first release, we provide raw and filtered count matrices covering approximately 73.0 million cells across 1,962 projects.

## Results

### Development and independent validation of UniScFlow

We established explicit rules for platform-specific read structures, barcode lists and repository metadata, including when to stop rather than make unsupported inferences. We iteratively refined these rules across 450 deliberately selected BioProjects (hereafter projects), spanning more than 20 single-cell technologies, diverse library types, atypical deposit structures and negative controls; 92 projects contained mixed library types or platforms (Fig. 1a; Supplementary Table 1). The panel comprised 295 mouse, 142 human and 13 other or mixed-species projects. For each deposit that could not be interpreted, we traced the cause, revised the corresponding rule and retested the revision on previously resolved projects.

**Fig. 1.**
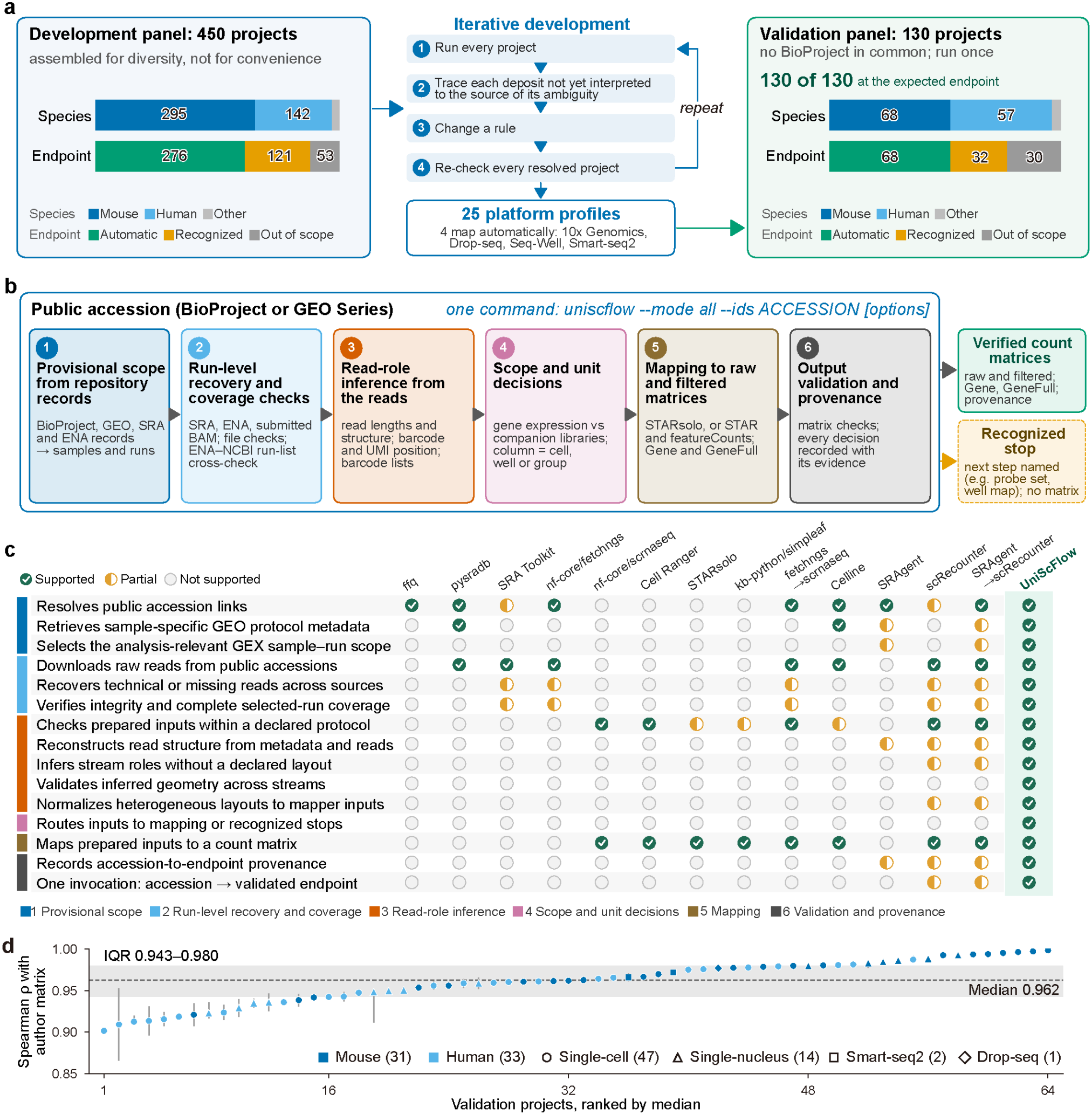
UniScFlow generates verified count matrices from public accessions. **a**, Development and independent validation: rules refined on 450 development projects (295 mouse, 142 human, 13 other; 92 with mixed library types or platforms), then the frozen rules run once on 130 independent projects (no BioProject in common; 68 mouse, 57 human, 5 other). Bars, projects by species and endpoint: automatic mapping, recognized stop and out of scope. **b**, The six stages run by a single command (Extended Data Fig. 1a) and the endpoints: verified raw and filtered count matrices with provenance, or a recognized stop that names the next step. GEX, gene expression; UMI, unique molecular identifier. **c**, Support for 15 steps from a public accession to a validated matrix (rows, grouped by the stages in **b**; last row, the whole path) in 11 existing tools (13 columns; two are pairs run in sequence) and UniScFlow: filled, supported; half-filled, partial; open, not supported (Methods). **d**, Spearman correlation between the summed expression profiles of UniScFlow and author-provided matrices, for the 64 of 68 automatically mapped validation projects with an author-provided matrix from the same libraries (141 samples): marker, project median; line, range across samples; dashed line and band, median and interquartile range (IQR) of the project medians; color, species; shape, technology (Supplementary Table 1).

This process yielded 25 platform profiles, four of which support automatic mapping (10x Genomics gene-expression chemistries excluding Flex, Drop-seq, Seq-Well and Smart-seq2) because we confirmed that their configurations can be determined reliably once the raw reads are interpreted and combined with repository metadata. The remaining 21 profiles are recognized but require additional information or processing beyond these sources, such as kit-specific barcode whitelists, experiment-specific well-to-sample manifests or protocol-specific read preprocessing. We therefore reserved automatic mapping for the four profiles to avoid generating plausible but incorrect matrices; for the others, UniScFlow reports the reason for stopping and the steps needed to proceed.

After freezing the rules, we evaluated UniScFlow without further rule changes on 130 independent projects with no overlap with the development panel. Projects were randomly selected within each platform using a fixed seed, up to a fixed number per platform (Supplementary Table 1). All 130 reached their expected endpoints: 68 were mapped automatically, generating complete, non-empty matrices; 32 received recognized stops identifying additional resource requirements; and 30 were correctly identified as outside the target scope.

### UniScFlow automates raw-read interpretation and verified matrix generation

A single UniScFlow command orchestrates six stages (Fig. 1b; Extended Data Fig. 1a). First, it defines a provisional set of samples and runs from BioProject, GEO, SRA and European Nucleotide Archive (ENA)^20^ metadata. Second, it retrieves and validates inputs for each run, including submitted BAM files, and verifies that all selected runs are represented. Third, it infers read-stream roles from read-length distributions, relationships among streams, barcode and UMI positions, and barcode-list matches, cross-checking repository metadata against sequencing evidence. Fourth, it distinguishes gene-expression libraries from companion assays and determines the unit represented by each matrix column. Fifth, it maps supported inputs using STARsolo or STAR with featureCounts^10,21,22^, generating raw and filtered count matrices with Gene and GeneFull counts. Finally, it validates the outputs and records the evidence underlying each decision. A matrix is designated as verified only when all selected runs are accounted for, read roles and strandedness are confirmed by sequencing evidence, and output validation checks pass.

We next evaluated three aspects of UniScFlow: capabilities relative to existing tools, matrix concordance and coverage of public sc/snRNA-seq platforms. First, among 11 existing tools assessed in 13 configurations (including two combined pipelines), none supported the complete accession-to-matrix workflow in one invocation. Only UniScFlow fully supported both read-role inference without a predefined layout and routing to mapping or a recognized stop (Fig. 1c). The closest comparator, the SRAgent–scRecounter pipeline underlying scBaseCount^11^, could not process several development projects despite sufficient mapping data because of its reliance on standard SRA dumps and read-length constraints. Examples included cell barcodes retained in submitted BAM files and barcode reads below its length threshold despite intact cell barcodes (Extended Data Fig. 1b).

Second, we assessed concordance between UniScFlow-processed and author-provided matrices from the same libraries in all 64 of the 68 automatically mapped validation projects that had author matrices. Summed expression profiles showed strong concordance despite differences in reference, annotation, filtering and counting (median Spearman correlation 0.962, interquartile range 0.943–0.980; Fig. 1d). In addition, across droplet samples (62 projects; 812,596 shared cells), a median of 100% of UniScFlow-called cells were also present in author matrices (interquartile range 98–100%) (Supplementary Table 1).

Finally, a systematic survey of GEO sc/snRNA-seq projects whose raw data became public in 2024–2025 identified 6,979 gene-expression projects (Methods). The four profiles supporting automatic mapping covered 6,006 projects (86.1%), while the remaining 21 profiles recognized another 875 (12.5%). Overall, the 25 profiles covered 6,881 projects (98.6%), leaving 98 (1.4%) outside their scope (Fig. 2a; Supplementary Table 2). Thus, UniScFlow combines capabilities absent from existing tools with reliable output and broad platform coverage.

**Fig. 2.**
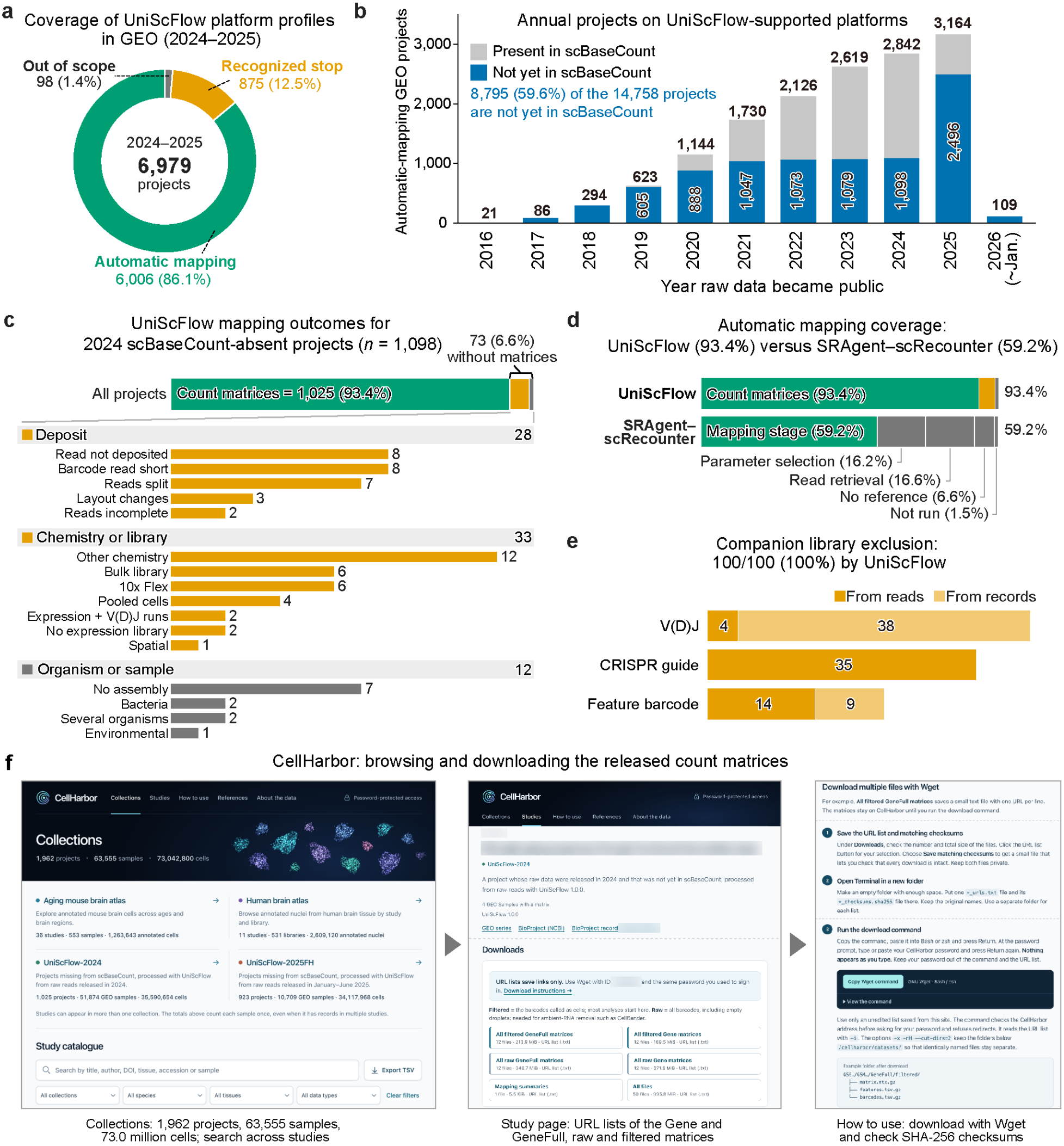
UniScFlow expands public-data coverage while reliably distinguishing gene-expression and companion libraries. **a**, The 6,979 GEO gene-expression projects whose raw data became public in 2024–2025, by route assigned from repository records: automatic mapping, recognized stop with the next step named (for example, 10x Flex) and out of scope. Colors as in Fig. 1. **b**, Projects supported for automatic mapping by the year their raw data became public, in or not yet in either scBaseCount release (2026, 1–12 January); the 2024 projects not yet in scBaseCount (UniScFlow-2024) are processed in **c** and **d**, and those of January–June 2025 in Extended Data Fig. 10. **c**, Outcomes of the 1,098 projects with UniScFlow: count matrices (27 through another project containing all their GEO Samples), recognized stop (deposit; chemistry or library) or out of scope (organism or sample) (Extended Data Fig. 2b,c). **d**, The same projects with UniScFlow (top, as in **c**) and SRAgent–scRecounter, run unmodified on the experiments of the 53,944 GEO Samples that UniScFlow selected (Methods): reached the mapping stage (green) or the stage where processing stopped (gray). Paired outcomes: Supplementary Table 2. **e**, Companion-library audit: 100 libraries drawn at random from scBaseCount matrices whose records declare a companion library and that have a median of fewer than 200 genes per cell; libraries by the type in their deposit records; dark and light, type identified by UniScFlow from the reads or from the deposit records (Extended Data Fig. 3c; Supplementary Table 1). **f**, CellHarbor, the portal of the released count matrices: the collections with the totals of the resource (left), a study page (middle) and its download instructions (right). The URL-list button on a study page saves a text file listing the URLs of the selected files, one per line (for example, the filtered GeneFull matrices of every GEO Sample of the study); a second button saves the matching SHA-256 checksums. The files are then retrieved with Wget (-x -nH --cut-dirs=2 -i <list>), which keeps one folder per GEO Series and GEO Sample, and checked against the saved checksums with sha256sum -c.

### UniScFlow expands public-data coverage while reliably distinguishing gene-expression and companion libraries

To assess the coverage of scBaseCount, a recent large-scale reprocessed resource^11^, among projects using platforms supported by UniScFlow for automatic mapping, we extended our systematic survey to GEO sc/snRNA-seq projects whose raw data first became public between 1 January 2016 and 12 January 2026. We classified the platforms represented in each project using GEO and SRA metadata, retained projects using supported platforms, and assigned each project a release year based on the earliest ENA public-release date among its experiments (Methods). We then matched each project’s SRA experiments against the two published scBaseCount releases (25 February 2025 and 12 January 2026), considering a project present if at least one experiment appeared in either. Of 14,758 projects using supported platforms, 8,795 (59.6%) had no SRA experiments in either release (hereafter, absent projects; Fig. 2b).

We next evaluated automatic mapping on the 1,098 absent projects whose raw data first became public in 2024 (hereafter, UniScFlow-2024). Applying UniScFlow to these projects yielded count matrices for 1,025 projects (93.4%), covering 51,874 of 53,944 GEO Samples (96.2%) and 35.6 million cells (Fig. 2c; Extended Data Fig. 2a,d). Of the 73 projects without matrices, 28 (38%) had deposits with missing, truncated or split reads needed for mapping, 33 involved chemistries or libraries outside the automatic profiles, and 12 were out of scope because no suitable reference genome was available for their organism or sample (Fig. 2c; Extended Data Fig. 2b,c). The resulting matrices spanned 69 organs and 58 organisms (Extended Data Fig. 2f; Supplementary Table 2). Extrapolating from these results, we estimate that UniScFlow could generate matrices for approximately 8,200 of the 8,795 absent projects (93.4%; 95% confidence interval, 8,100–8,300 projects or 91.9–94.5%; Methods).

To assess whether matrix generation depended on dataset characteristics, we excluded the 12 out-of-scope projects and stratified the remaining 1,086 projects by organism, platform, organ system and single-cell versus single-nucleus assay, retaining projects without matrices in each group (Methods). Matrix-generation rates were generally similar across groups (Extended Data Fig. 2e): 94.1% for mouse (556 of 591), 94.5% for human (325 of 344), 94.6% for 10x Genomics (937 of 991), 90.5% for Smart-seq2 (67 of 74), and 95.2% and 98.4% for single-cell and single-nucleus projects, respectively, with no significant difference among organisms (χ² = 2.40, d.f. = 5, permutation *P* = 0.81), platforms (χ² = 3.36, d.f. = 3, *P* = 0.25), single-cell and single-nucleus assays (χ² = 3.53, d.f. = 3, *P* = 0.25) or organ systems (χ² = 23.8, d.f. = 17, *P* = 0.14).

To assess how often deposits required interpretation before mapping, we examined the read layouts and repository records of all 51,874 GEO Samples from the 1,025 projects for which UniScFlow generated count matrices. In 681 projects (6,329 GEO Samples), nonstandard read layouts or missing or inconsistent repository metadata required additional interpretation before mapping (Extended Data Fig. 3a). These fell into two groups. In the first, the files departed from the standard layout: for example, an index read was placed in the first file (2,420 GEO Samples), Smart-seq2 index reads preceded the cDNA reads (1,099), or the reads were available only in submitted BAM files (1,036). In the second, the records did not match the reads: 10x chemistry or strand was missing from or contradicted the record (1,701), and libraries recorded as 10x Genomics carried no 10x cell barcode in their reads and were plate-based full-length libraries (861). For five GEO Samples, each with a departure that required interpretation, mapping the files and records as deposited put almost no reads into the count matrix (0–5%), whereas UniScFlow put 44–74%, within the range of deposits that required no interpretation (Extended Data Fig. 3b).

We also ran SRAgent–scRecounter on the same 1,098 projects. It reached the mapping stage for 650 projects (59.2%), significantly fewer than the 1,025 projects (93.4%) for which UniScFlow generated count matrices (exact McNemar *P* = 9 × 10⁻¹⁰⁷; Fig. 2d; Methods). We also restricted the comparison to the 1,014 projects from organisms supported by scBaseCount. Even within this subset, the difference remained significant (650, 64.1% versus 956, 94.3%; exact McNemar *P* = 2 × 10⁻⁸⁶).

Finally, to assess whether UniScFlow also reliably excludes non–gene-expression libraries, we randomly selected 100 non–gene-expression libraries from scBaseCount (Methods). UniScFlow excluded all 100 from gene-expression mapping and identified each correctly as a V(D)J or feature-barcode library (100 of 100 against the types in the reads): 53 from the reads alone, including one that its deposit record misidentified, and 47 from the repository records (Fig. 2e; Extended Data Fig. 3c; Supplementary Table 1).

### A 553-sample aging mouse brain atlas rebuilt from raw reads

To demonstrate the utility of UniScFlow’s uniformly reprocessed matrices for biological discovery, we constructed an aging mouse brain atlas from raw reads (Fig. 3a). Both single-cell and single-nucleus profiles contributed, and 448 samples came from young (2–6 months) or old (at least 18 months) mice (Fig. 3b; Extended Data Fig. 4a; Supplementary Table 3). Of 553 samples, 453 (82%) were absent from scBaseCount (Fig. 3c).

**Fig. 3.**
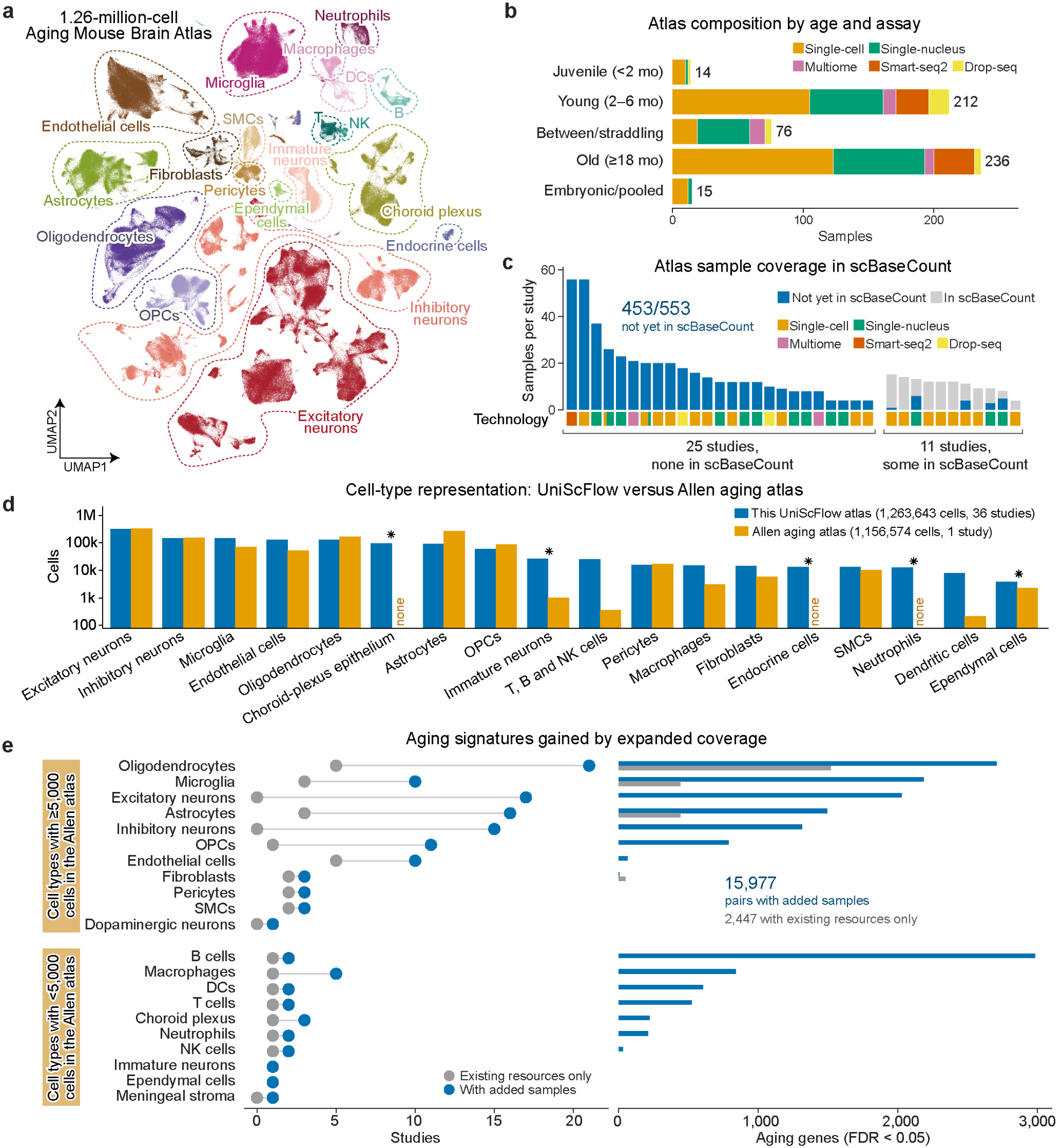
A 553-sample aging mouse brain atlas rebuilt from raw reads. **a**, Uniform manifold approximation and projection (UMAP) of the scVI embedding of 1,263,643 cells from 36 studies and 553 samples, by cell type; light gray, other or mixed (13,000 cells). OPCs, oligodendrocyte precursor cells; SMCs, smooth muscle cells; DCs, dendritic cells; NK, natural killer. **b**, Samples by age group and technology: juvenile, <2 months; young, 2–6 months; old, ≥18 months; between or straddling these ages; embryonic or pooled donors. mo, months. **c**, Samples per study not yet in scBaseCount (blue) or in scBaseCount (gray); strip, technology. **d**, Cells per cell type in this atlas and in the Allen aging atlas (1,156,574 cells; subclasses mapped to the cell types in **a**; log scale); none, no Allen subclass. Asterisks, larger per-sample cell share than in the Allen aging atlas (391 samples versus 144 libraries not sorted for a cell type; one-sided Mann–Whitney test, Benjamini–Hochberg FDR < 0.05; Supplementary Table 4). **e**, Contributing studies (left) and aging genes (right; permutation FDR < 0.05) per cell type of the aging analysis (T and NK cells counted separately; dopaminergic neurons and meningeal stroma included), with existing-resource samples only (gray; 48 samples from 7 studies) and with the added samples (blue; 206 samples from 28 studies); rows grouped by cells in the Allen aging atlas (underrepresented, fewer than 5,000). Fixed-effect meta-analysis with within-study age permutation on ambient-RNA-corrected counts; B cells and macrophages, subtyped cells only (Fig. 4).

We compared our atlas with the Allen aging mouse brain atlas^19^, the most extensive single-laboratory single-cell reference to date, comprising 1,156,574 cells from 16 brain regions of 2- and 18-month-old mice. The atlases were comparable in overall size, with neuronal (458,737 versus 475,822 cells), glial (422,055 versus 583,976 cells) and vascular (155,941 versus 78,828 cells) populations of similar magnitude. However, the UniScFlow-derived atlas better represented cell types sparsely sampled or absent in the Allen aging atlas, including choroid-plexus epithelial cells (94,391 versus none), neutrophils, immature neurons, ependymal cells and endocrine cells from glands profiled in one study (pineal, pituitary, thyroid and adrenal), each with a larger per-sample cell share (false discovery rate (FDR) < 0.05). It also contained substantially more lymphocytes (25,512 T, B and natural killer (NK) cells versus 363; Fig. 3d).

### Cross-study aging signatures agree with and extend the Allen aging atlas

To identify aging genes across studies, we performed a fixed-effect meta-analysis of untreated or control young and old animals. Of 295 eligible samples from 34 studies, 206 from 28 studies met per-cell-type requirements for at least one test (Methods). Within each study, age effects were estimated from ambient-RNA-corrected counts (CellBender; see below) aggregated per sample (pseudobulk), with significance calibrated by permuting age within studies.

We then identified 15,977 age-associated gene–cell-type pairs across 15 cell types (FDR < 0.05), most in B cells (2,981), oligodendrocytes (2,705), microglia (2,186) and excitatory neurons (2,026; Fig. 3e; Supplementary Tables 4 and 5). Capping each study’s weight at 50% retained 57– 100% of aging genes, with gene-wise *z*-scores closely correlated with the main analysis (ρ = 0.93– 1.00; Extended Data Fig. 5a). In contrast, restricting the analysis to the 114 eligible samples from 12 studies represented in scBaseCount or CELLxGENE, of which 48 from 7 studies met the per-cell-type requirements, yielded only 2,447 age-associated gene–cell-type pairs across four cell types (Fig. 3e). Importantly, in cell types sufficiently sampled in both atlases, our signatures agreed with the independent Allen aging atlas in seven major cell types: excitatory and inhibitory neurons, oligodendrocytes, oligodendrocyte precursor cells (OPCs), astrocytes, endothelial cells and microglia. Among genes significant in both atlases, age effects correlated in every cell type (Spearman ρ = 0.78– 0.94; all *P* < 1 × 10⁻¹²) and directions agreed for 96–100% of genes (Fig. 4a).

**Fig. 4.**
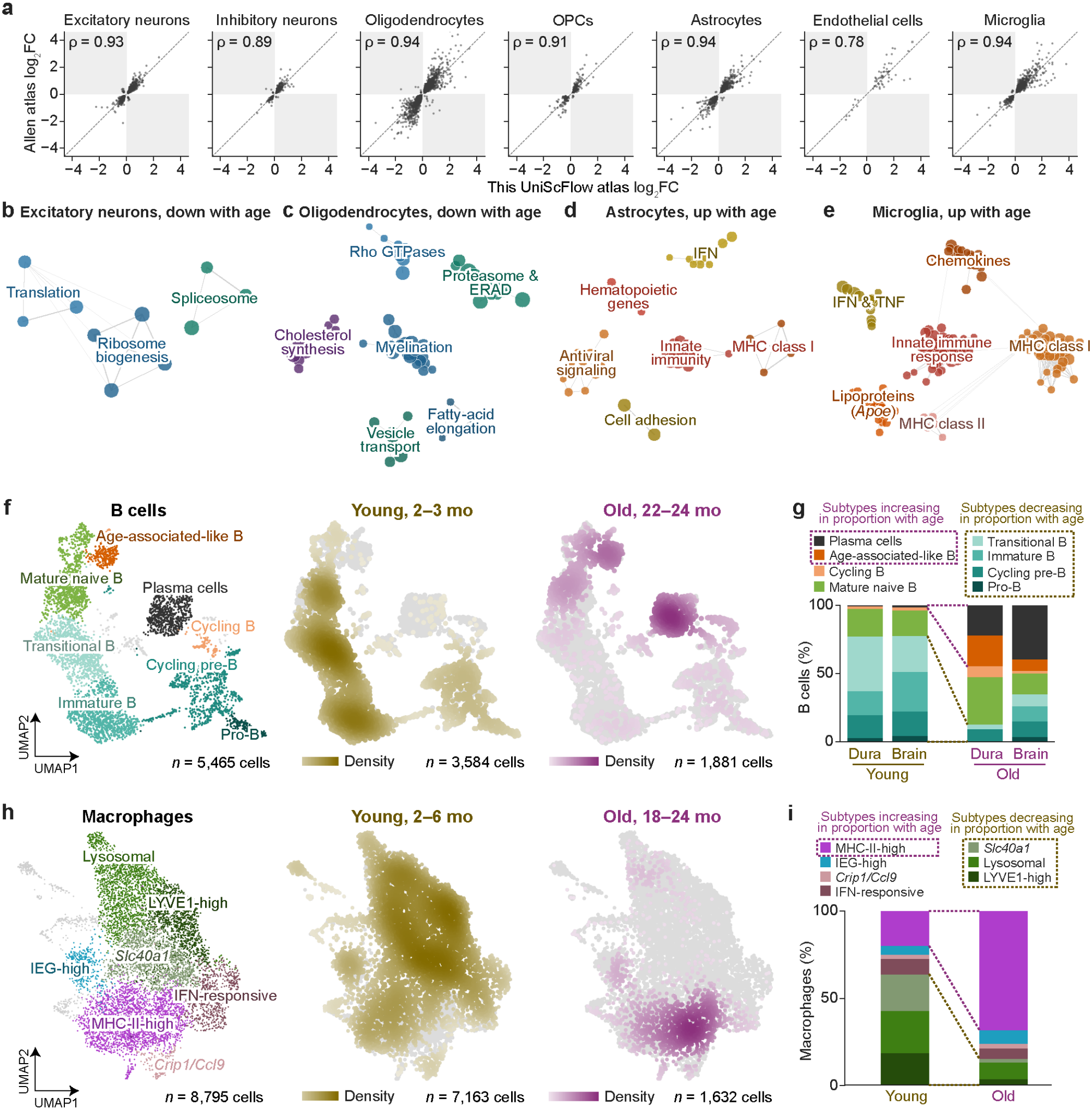
Aging signatures agree with the Allen aging atlas, resolve cell-type-specific programs and reveal immune-cell shifts at the brain borders. **a**, Log₂ fold changes of genes significant in both this atlas and the Allen aging atlas (limma; libraries without fluorescence-activated cell sorting (FACS) enrichment) in seven cell types, with Spearman ρ; dashed line, identity; shaded, opposite directions. b – e, Pathways changed with age in excitatory neurons (b, down), oligodendrocytes (c, down), astrocytes (**d**, up) and microglia (**e**, up), by preranked gene set enrichment analysis of the permutation-calibrated aging statistic (adjusted *P* < 0.05). Dots, pathways (size, leading-edge genes); lines, shared genes (Jaccard index ≥ 0.1 within clusters, ≥ 0.25 between clusters); colors, Leiden clusters of pathways, named from their member pathways and leading-edge genes. Up to six clusters per map; every cluster and pathway, Supplementary Table 5; other cell types and directions, Extended Data Fig. 5b–k. ERAD, endoplasmic-reticulum-associated degradation; IFN, interferon; MHC, major histocompatibility complex; TNF, tumor necrosis factor. **f**, B-cell subtypes in the two studies testable for B-cell aging (markers, Extended Data Fig. 6a; gray, unresolved or doublet-like), with young (2–3 months; 3,584 cells) and old (22–24 months; 1,881 cells) cells colored by density within age group. **g**, Shares of the eight subtypes among the subtyped cells by age group and study (dura, 633 young and 699 old cells; brain with leptomeninges, 2,887 and 1,008); per library, Extended Data Fig. 6c. **h**, Border-associated macrophages (BAMs; five studies; seven subtypes, Extended Data Fig. 6e,f; gray, flagged clusters), with young (2–6 months; 7,163 cells) and old (18–24 months; 1,632 cells) cells colored as in **f**. **i**, Shares of the seven subtypes among the subtyped macrophages of young and old mice (pooled over the five studies; 6,712 and 1,580 cells; MHC-II-low BAMs, the three subtypes decreasing with age); per library, Extended Data Fig. 6g. **g**,**i**, Linear model of the per-library logit share on study and age (Methods). IEG, immediate-early gene; mo, months; OPCs, oligodendrocyte precursor cells.

Pathway analysis of these signatures further revealed coherent, cell-type-specific aging programs consistent with previous reports^23^ (Fig. 4b–e; Extended Data Fig. 5b–k). Excitatory and inhibitory neurons downregulated spliceosome programs^24^ (Fig. 4b; Extended Data Fig. 5d), and oligodendrocytes downregulated cholesterol and very-long-chain fatty-acid synthesis together with myelination genes (Fig. 4c). Oligodendrocytes and astrocytes upregulated interferon and inflammatory-response programs^25–27^ (Fig. 4d; Extended Data Fig. 5e), whereas proteasome and mitochondrial-respiration programs declined in OPCs, astrocytes and endothelial cells^28^ (Extended Data Fig. 5g,h,j). Microglia gained antigen-presentation (major histocompatibility complex (MHC) class I and II), chemokine and *Apoe*-associated lipid programs while losing TGF-β signaling^29–31^ (Fig. 4e; Extended Data Fig. 5k).

We next examined the 5,404 age-associated gene–cell-type pairs in seven cell types underrepresented in the Allen aging atlas (fewer than 5,000 cells per type or none; Fig. 3d,e; Methods), most in B cells (2,981 pairs). B-cell aging was testable in two studies, one profiling the dura^32^ and the other the brain and leptomeninges. After aligning the datasets, we classified 5,227 B cells into eight subtypes (Fig. 4f; Extended Data Fig. 6a,b; Supplementary Table 4). We observed a marked age-associated shift in B-cell subtype composition: developing B cells (pro-B to transitional) decreased from 77.5% to 32.4% of subtyped cells (means per library), whereas age-associated-like B cells increased from 0.4% to 12.2% and plasma cells from 1.2% to 27.4% (all *P* < 3 × 10⁻⁵; Fig. 4g). These changes were directionally consistent across both studies (Extended Data Fig. 6c). These subtype shifts accounted for most of the B-cell aging signature: after excluding plasma and age-associated-like B cells and re-estimating age associations, 444 of the 2,981 aging genes remained, whereas removing the same numbers of randomly selected cells retained a median of 2,663 (Extended Data Fig. 6d).

Macrophages had the second-largest set of aging genes among Allen-underrepresented cell types. Clustering 8,795 macrophages from five studies identified seven border-associated macrophage (BAM) subtypes annotated with established markers (Fig. 4h; Extended Data Fig. 6e,f). With age, MHC class II (MHC-II)-high BAMs increased from 16.2% to 40.6% of subtyped macrophages (means per library; *P* = 3 × 10⁻⁶; higher in all five studies), whereas MHC-II-low BAMs declined from 50.6% to 22.9% (*P* = 5.5 × 10⁻⁴; lower in three of five studies; Fig. 4i; Extended Data Fig. 6g). Unlike in B cells, excluding MHC-II-high BAMs left 458 of the 838 aging genes, within the range after removing the same numbers of randomly selected cells (260–463; Extended Data Fig. 6h), indicating that the increase in MHC-II-high BAMs does not account for the macrophage aging signature.

### The UniScFlow-derived aging mouse brain atlas reveals cell-type-resolved patterns of ambient RNA

By retaining unfiltered raw-droplet matrices, UniScFlow allowed us to estimate contributions of ambient RNA—transcripts released by damaged cells and captured in droplets containing other cells^13,33^—by gene, cell type and technology from counts removed during correction (Methods). We thus constructed a cell-type-resolved ambient-RNA map from 239 droplet samples across 33 studies, using CellBender to estimate and remove ambient RNA.

Single-nucleus and single-cell profiles differed in both the extent and cellular distribution of ambient-RNA contamination. The median fraction of counts attributed to ambient RNA was higher in single-nucleus than single-cell profiles (5.4% versus 1.1% per sample and cell type; *P* = 3 × 10⁻⁸). In single-nucleus profiles, heavy contamination was concentrated in glial cells: 29% of expressed genes in oligodendrocytes, 27% in astrocytes, 24% in OPCs and 8% in microglia had at least 30% of their counts attributed to ambient RNA (Fig. 5a; Extended Data Fig. 7a; Supplementary Table 5). In contrast, contamination in single-cell profiles was more broadly distributed across cell types, with microglia and oligodendrocytes followed by endothelial cells among the most affected (Fig. 5a).

**Fig. 5.**
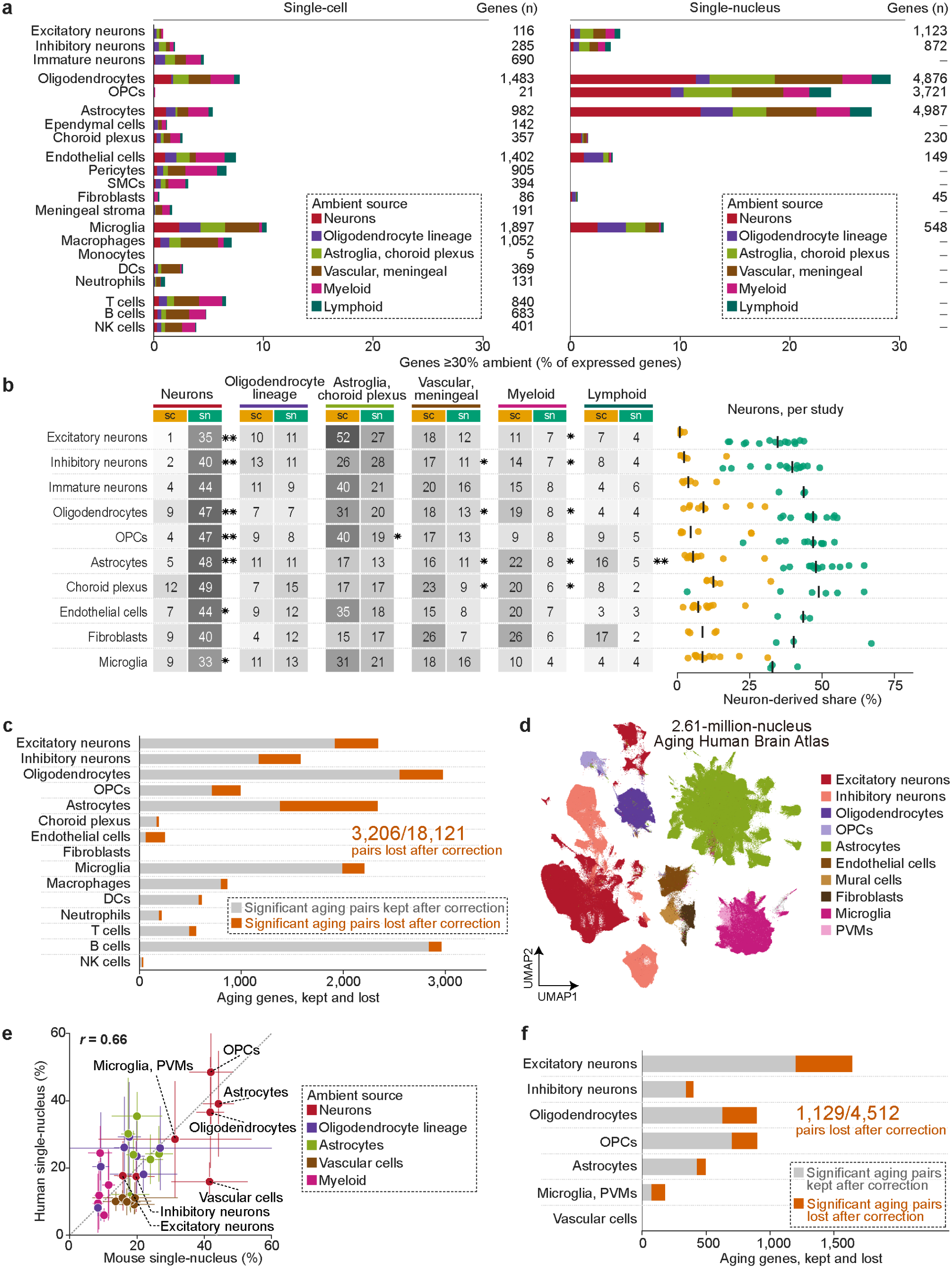
A cell-type-resolved map of ambient RNA and its effect on aging genes. Ambient RNA, the counts removed by CellBender in 239 droplet samples from 33 mouse atlas studies (**a**–**c**) and in 531 libraries from 11 human brain single-nucleus studies (**d**–**f**); units, single-sample or single-library cell-type pseudobulks of ≥20 cells or nuclei. Source of a gene, the cell type expressing it most highly after correction, grouped into lineages (astroglia and choroid plexus: astrocytes, ependymal cells and choroid-plexus epithelium; vascular and meningeal: endothelial cells, pericytes, SMCs, fibroblasts and meningeal stroma); a cell type’s own genes belong to no source lineage. **a**, Share of expressed genes (≥50 raw counts) with ≥30% of their counts ambient, by source lineage, in the 30 combinations of receiving cell type and technology with ≥5 units; right, number of these genes (–, <5 units). Multiome: Extended Data Fig. 7a. **b**, Share of the ambient counts by source lineage in the ten cell types with ≥3 single-cell and ≥3 single-nucleus studies (Multiome not included) (medians across studies; sc, single-cell; sn, single-nucleus); asterisks, sc versus sn Mann–Whitney test across studies, Benjamini–Hochberg FDR * < 0.05, ** < 0.01 (Supplementary Table 4). Right, neuron-derived share per study; ticks, medians. **c**, Aging genes (permutation FDR < 0.05) before and after correction on the same units, kept and lost, in the 15 cell types with an aging gene; gained pairs not shown. **d**, Integrated UMAP of 2,609,120 nuclei by cell type; light gray, 32,074 nuclei without a resolved type. Mural cells, pericytes and SMCs. **e**, Share of the ambient counts of each cell class from each source lineage in human versus mouse single-nucleus profiles, with the seven classes resolved in both species: dots, means across studies (per-study values, Supplementary Table 4); bars, 95% confidence intervals; dotted line, identity; the 32 combinations with ≥3 studies in each species; *r*, Pearson correlation. **f**, Aging genes in human donors without a neurological or psychiatric diagnosis before and after correction, as in **c** (units, donor × cell-type pseudobulks of ≥10 nuclei). DCs, dendritic cells; NK, natural killer; OPCs, oligodendrocyte precursor cells; PVMs, perivascular macrophages; SMCs, smooth muscle cells.

The inferred cellular origins of ambient RNA also differed markedly between technologies (Fig. 5b). Assigning each removed gene to its highest-expressing cell type (Methods), we found that neurons contributed 33–49% of ambient counts across examined cell types in single-nucleus studies, compared with 1–12% in single-cell studies (FDR < 0.05 in seven of ten cell types). Conversely, in single-cell studies, the astroglial and choroid-plexus lineage was the largest inferred source in seven of ten cell types (26–52%).

Ambient RNA also affected aging signatures. Before correction, 18,121 gene–cell-type pairs were age-associated; 3,206 (18%) were no longer detected afterward, while 1,062 new pairs emerged (Fig. 5c). The largest loss occurred in astrocytes, where 957 (41%) aging genes, including neuronal genes *Slc12a5*, *Syt5* and *Vgf*, were lost, followed by oligodendrocytes (420; 14%) and excitatory neurons (418; 18%). These signatures had passed cross-study meta-analysis, showing that cross-study consistency alone does not exclude contamination-related effects. Notably, our map also identified potentially affected signatures in the Allen aging atlas: 45 of its 2,839 covered aging pairs (1.6%, no higher than among all measurable genes) had at least 30% ambient contribution in our single-cell profiles, including the myelin genes *Mbp*, *Plp1* and *Mobp* in neurons and smooth muscle cells and the neuronal gene *Snap25* in astrocytes (Extended Data Fig. 7b; Supplementary Table 5).

To assess whether the ambient-RNA contamination patterns observed in mice were conserved in humans, we reprocessed 11 human brain single-nucleus studies (531 libraries; 2,609,120 annotated nuclei from 368 donors aged 4–100 years) and estimated ambient RNA as in mice (Fig. 5d; Extended Data Fig. 7c; Methods). To compare species, we recounted mouse single-nucleus profiles with the seven cell classes resolved in both species (Methods). The sources of ambient RNA were similar between species (Pearson *r* = 0.66 across 32 combinations of cell class and source lineage, *P* = 3.9 × 10⁻⁵; Fig. 5e), with neurons as the largest source in astrocytes, oligodendrocytes and OPCs in both species. Correction also changed human aging signatures (Methods): of 4,512 age-associated gene–cell-type pairs in donors without a neurological or psychiatric diagnosis, 1,129 (25%) were no longer detected and 444 new pairs emerged (Fig. 5f).

### The UniScFlow-derived aging mouse brain atlas reveals cell-type-resolved differences between single-nucleus and single-cell profiles

Single-nucleus and single-cell RNA-seq data are increasingly combined in brain atlases, yet comparisons of cell-type-specific expression differences have largely been limited to individual studies^34,35^. Uniform reprocessing with UniScFlow enabled cross-study comparison of these technologies while minimizing computational processing differences (Methods).

This comparison revealed widespread expression differences within the same cell types. Across neurons, oligodendrocyte-lineage cells and astrocytes, 6.4–15.9% of expressed genes were at least twofold higher in single-nucleus profiles and 16.6–23.6% in single-cell profiles; these differences persisted in leave-one-laboratory-out analyses (Fig. 6a; Extended Data Fig. 8a). Single-nucleus profiles had fewer ribosomal-protein, mitochondrial and histone transcripts and fewer immediate-early and heat-shock transcripts across cell types, the latter reported to respond to tissue dissociation^36,37^. Conversely, they showed higher expression of a set of long non-coding RNAs, including *Malat1*, *Neat1* and *Meg3* (Extended Data Fig. 8b). At the level of gene sets, single-cell profiles captured more of the ribosome, proteasome, oxidative-phosphorylation and mitochondrial-import programs across neurons and glia, of the synaptic vesicle cycle and G-protein signaling in neurons, and of the inflammatory response in neurons, endothelial cells and microglia, whereas single-nucleus profiles captured more of histone methylation, SWI/SNF chromatin remodeling, DNA-damage checkpoints and receptor tyrosine kinase, mTOR and Rho GTPase signaling, mainly in glia and endothelial cells and rarely in neurons (Fig. 6b; Extended Data Fig. 8c,d).

**Fig. 6.**
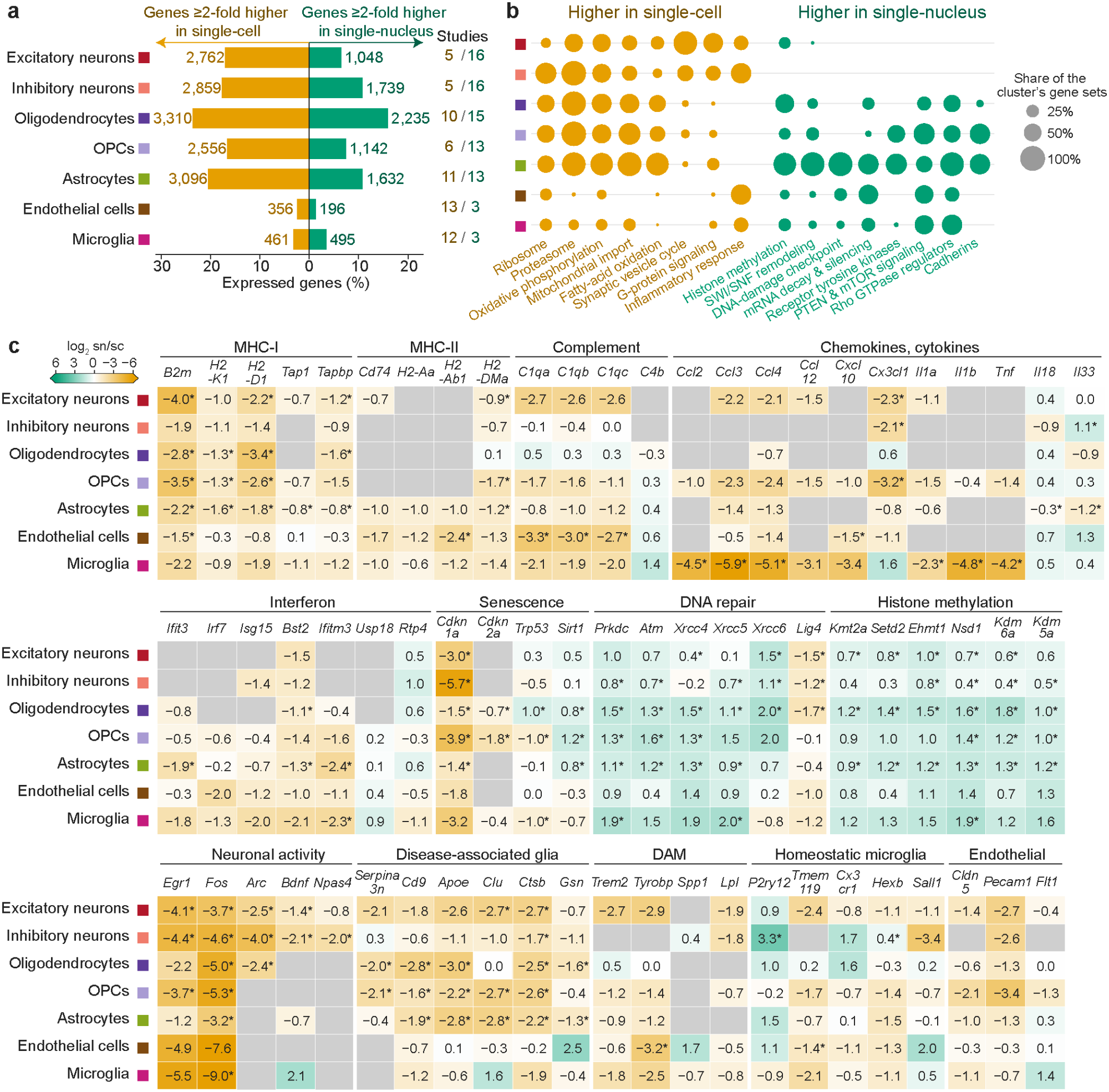
Cell-type-resolved differences between single-nucleus and single-cell profiles. Single-nucleus (sn, including Multiome) and single-cell (sc) studies of young and old mice from the aging analysis, with ambient RNA removed by CellBender; study means of log₂(CPM+1) of single-sample cell-type pseudobulks compared by Welch’s *t*-test across studies (at least two per technology; Benjamini–Hochberg FDR). **a**, Expressed genes (log₂(CPM+1) ≥ 1 in either technology) at least twofold higher in sc (left) or sn (right) profiles relative to the median expressed gene (FDR < 0.05): shares, with gene counts; right, studies (sc/sn). **b**, Gene sets captured more in sc (orange) or sn (green) profiles by preranked gene set enrichment analysis (GSEA): for 16 clusters of gene sets (eight per direction), the share of the cluster’s sets with adjusted *P* < 0.05 in each cell type (dot area); all clusters, Extended Data Fig. 8c,d. **c**, Genes examined in every cell type, from MSigDB 2024.1 mouse gene sets and the literature (Supplementary Table 4): log₂ sn/sc relative to the median expressed gene (orange, higher in sc; green, higher in sn); *, FDR < 0.05; gray, not expressed. All marker and state genes: Extended Data Fig. 9. CPM, counts per million; DAM, disease-associated microglia; MHC, major histocompatibility complex; OPCs, oligodendrocyte precursor cells.

These differences extended to genes used to define biologically important cell states (Fig. 6c; Extended Data Fig. 9). Relative to other genes, disease-associated astrocyte markers^38^ (*Apoe*, *Clu*, *Ctsb*, *Cd9* and *Gsn*) were 2.5–7.2-fold lower in single-nucleus profiles, as were disease-associated oligodendrocyte markers^39^ (*Serpina3n*, *H2-D1*, *B2m* and *Cd9*; 3.9–11-fold) and MHC class I genes in OPCs^40^ (*H2-D1* and *B2m*; 6.1–12-fold; all FDR < 0.05). Activity-regulated genes in excitatory neurons (*Egr1*, *Fos*, *Arc* and *Bdnf*) were 2.7–17-fold lower in single-nucleus profiles^41,42^. In microglia, with only three single-nucleus studies available, the examined homeostatic and disease-associated markers showed no significant differences between technologies^43^, whereas the inflammatory chemokines and cytokines *Ccl2*, *Ccl3*, *Ccl4*, *Il1b* and *Tnf* were 19–62-fold higher in single-cell profiles^29,37^ (all FDR < 0.05). Across cell types, the MHC class I genes *B2m* and *H2-D1* were 2.9–16-fold and 3.5–11-fold lower in single-nucleus profiles in five and four of the seven cell types, respectively, as was the senescence-associated *Cdkn1a* (2.7–52-fold, five cell types; all FDR < 0.05), whereas MHC class II, complement and interferon-response genes differed at least twofold in at most two cell types each. Conversely, ten of the 12 DNA-repair and histone-methylation genes were 2.0–4.1-fold higher in single-nucleus profiles in two to four cell types each (all FDR < 0.05), whereas *Lig4* was higher in single-cell profiles (Fig. 6c). The patterns were also supported within a study that profiled shared cell types with both technologies (embryonic choroid plexus; Spearman ρ = 0.53–0.83; Supplementary Table 4). Thus, cell-state signatures can reflect profiling technology as well as underlying biology, and our results provide a reference for selecting markers and comparing states across studies (Supplementary Table 5).

### UniScFlow count matrices released as a resource

We release the count matrices generated in this study as a public resource with three components, all available for download at https://neuroinformatics-fileserver.kuhp.kyoto-u.ac.jp/cellharbor/ (Fig. 2f; Data availability). The first, UniScFlow-2024, comprises the 1,098 projects described above, of which 1,025 yielded count matrices (51,874 GEO Samples; 35.6 million cells). The second, UniScFlow-2025FH, applies the same selection criteria to projects whose raw data first became public in January– June 2025 (Methods). Of these 994 projects, 923 yielded count matrices (10,709 GEO Samples; 34.1 million cells), 71 ended in a recognized stop and none were out of scope (Extended Data Fig. 10b–d; Supplementary Table 2c). The matrix-generation rate was 92.9%, similar to that of UniScFlow-2024 (93.4%). The third component comprises the mouse and human brain atlases (553 samples and 1.26 million cells; 531 libraries and 2.61 million nuclei). Each sample comes with Gene and GeneFull counts, a mapping summary and per-sample provenance. Together, the three components provide raw and filtered count matrices for 73.0 million cells across 1,962 projects (Extended Data Fig. 10a).

## Discussion

UniScFlow addresses a key barrier to public sc/snRNA-seq data reuse: transforming heterogeneous raw-read deposits into verified, comparable count matrices. Starting from public accessions, it retrieves sequencing data across multiple sources and formats, including FASTQ and BAM files, and integrates sequence evidence with repository metadata to determine read roles, assay identities and mapping configurations at the run level. UniScFlow supports one-command automatic mapping for four platform profiles—10x Genomics (excluding Flex), Drop-seq, Seq-Well and Smart-seq2—which accounted for 86% of GEO sc/snRNA-seq gene-expression projects in 2024–2025. To ensure reliable outputs, matrices are designated as verified only after confirming input completeness, read roles and strandedness, and output validity. Compared with the closest existing pipeline, UniScFlow achieved broader processing coverage and correctly excluded companion libraries from gene-expression mapping in a targeted comparison. Together, these findings demonstrate that UniScFlow has the capabilities needed to reliably reprocess heterogeneous public datasets at scale with minimal user intervention. Furthermore, alongside the software, we release raw and filtered count matrices for 73.0 million cells across 1,962 projects (Fig. 2f; Data availability), most of which are absent from scBaseCount^11^.

A key distinction of UniScFlow is its systematic, run-level interpretation of deposited reads rather than reliance on repository metadata or predefined read layouts alone. Incomplete or inaccurate deposit records can prevent successful mapping or, more concerningly, produce seemingly valid matrices containing only a fraction of the deposited reads (Extended Data Fig. 3a,b). The closest comparator, the SRAgent–scRecounter pipeline underlying scBaseCount, also examines reads by testing candidate mapping parameters on read subsets. However, its reliance on standard input formats and layouts limits its ability to process deposits such as BAM-only submissions and libraries with nonstandard barcode-read lengths (Extended Data Fig. 1b). In contrast, UniScFlow’s read-interpretation rules were iteratively refined across 450 diverse real-world projects. This iterative development enabled more comprehensive interpretation of heterogeneous public deposits and helps explain UniScFlow’s significantly broader processing coverage (Fig. 2d). Beyond coverage, UniScFlow correctly excluded all 100 tested companion libraries from gene-expression mapping (Fig. 2e). Thus, UniScFlow automates decisions that would otherwise require manual judgment, combining broader processing coverage and more reliable library discrimination than existing tools.

Beyond the software itself, our work provides resources that complement existing collections such as scBaseCount and CELLxGENE, including large-scale human and mouse brain atlases, cell-type-resolved maps of technical biases, and uniformly processed raw and filtered count matrices spanning 73.0 million cells. Indeed, broader data coverage enabled the construction of an expanded aging mouse brain atlas, yielding 15,977 age-associated gene–cell-type pairs across 15 cell types, compared with only 2,447 pairs across four cell types when the analysis was restricted to samples represented in existing collections (Fig. 3e). The expanded atlas also revealed age-associated shifts in brain-border B-cell and macrophage subtype composition, extending previous descriptions of some of these shifts^44,45^ to a systematic examination across independent studies. Furthermore, retaining raw-droplet matrices enabled cell-type-resolved mapping of ambient RNA contamination across mouse and human brain studies, revealing systematic contamination of glial signatures by neuron-derived transcripts at a scale beyond that of previous studies^46^ and changes in detected aging associations after correction (18% in mouse and 25% in human). Uniform processing also revealed technology-associated differences in widely used disease-related cell-state markers between single-cell and single-nucleus profiles. Together, these resources support broader biological discovery, systematic assessment of technical biases and informed selection of profiling technologies.

Several limitations warrant consideration. First, automatic mapping currently supports four platform profiles; other recognized technologies require additional information or processing that cannot be reliably inferred from deposited reads and public resources. Second, the SRAgent–scRecounter comparison was restricted to projects absent from scBaseCount and therefore does not assess the pipeline’s performance on deposits already included in that resource. Third, uniform processing cannot eliminate biological and experimental heterogeneity, and our primarily cross-study single-cell–single-nucleus comparison may partly reflect differences in tissue sampling and preparation, although a within-study comparison supported the observed patterns. Finally, the cellular origins of ambient RNA were inferred from expression profiles rather than measured directly, and aging associations lost after correction were not independently verified as spurious.

Overall, UniScFlow provides a generalizable framework for transforming heterogeneous public deposits into verified, comparable count matrices while enabling researchers to extend existing resources beyond their current coverage. We plan to incorporate newly deposited projects and earlier projects absent from scBaseCount every three months using the same workflow and per-sample provenance, with the long-term goal of providing uniformly processed matrices for all technically reprocessable public sc/snRNA-seq datasets. As public datasets continue to accumulate, UniScFlow offers a foundation for their systematic, reproducible and more comprehensive reuse.

## Methods

### Project panels and validation endpoints

Throughout, “project” refers to a BioProject, “deposit” to the records and reads submitted under it, and “sample” to a GEO Sample unless stated otherwise. We selected the 450 projects of the development panel for diversity and iteratively refined UniScFlow on them. The 130 validation projects had no overlap with the development panel. We assigned their expected endpoints from the deposit records and FASTQ files and evaluated each endpoint per project (Supplementary Note 1; Supplementary Table 1).

A project reached the automatic-mapping endpoint when UniScFlow selected the expected assay, GEO Samples and runs, completed without error and generated a complete, non-empty matrix with consistent dimensions. It reached a recognized stop or an out-of-scope endpoint when UniScFlow stopped with the expected reason and generated no matrix.

### The UniScFlow workflow

UniScFlow 1.0.0 is implemented in Python and shell. A single command, uniscflow --mode all --ids, takes an accession and user-supplied reference resources and runs the six stages shown in Fig. 1b (Supplementary Note 1). UniScFlow maps barcode-based platforms with STARsolo, generating raw and filtered matrices with Gene and GeneFull counts, and processes Smart-seq2 data with STAR and featureCounts or with STARsolo in SmartSeq mode.

### Comparison with existing tools

We compared UniScFlow with 11 existing tools covering parts of the workflow from a public accession to a count matrix, assessed in 13 configurations including two combined pipelines^7–11,15,47–50^ (Fig. 1c). We ran each tool and reviewed its public code and documentation. For each of 15 steps, we scored a configuration as supported only when it met the core requirement of the step, as partial when it met part of that requirement, and as not supported otherwise (Supplementary Note 1, which also describes Extended Data Fig. 1b).

### Concordance with author matrices

For the 68 automatically mapped validation projects, we compared UniScFlow matrices with the author-provided matrices in the GEO supplementary files. An author-provided matrix from the same library was available for 141 GEO Samples from 64 projects. For each GEO Sample, we summed counts across cells and computed the Spearman correlation across genes expressed in both matrices. Each project was summarized by its median. For the 137 droplet samples (62 projects), we also computed the share of UniScFlow-called cells that were also present in the author’s matrix (Supplementary Note 2).

### Deposit surveys and scBaseCount coverage

We identified candidate projects using two GEO DataSets queries for sc/snRNA-seq series, run on 22 May and 7 November 2026 (Supplementary Note 3). We classified the platforms represented in each project using its SRA and GEO records and assigned the project to automatic mapping, a recognized stop or out of scope. We considered a project present in scBaseCount if at least one of its SRA experiments appeared in either published release, and absent otherwise.

To estimate how many absent projects would yield count matrices, we applied the proportion of UniScFlow-2024 projects that yielded matrices (see below) to the remaining absent projects and added the UniScFlow-2024 projects with matrices. The 95% confidence interval was derived from the Wilson interval of this proportion^51^ (Supplementary Note 3).

### The UniScFlow-2024 resource

The resource comprised all surveyed projects whose raw data became public in 2024, that used a platform supported for automatic mapping and that were not yet in either scBaseCount release: 1,098 projects. Human GEO Samples were mapped to GRCh38 with GENCODE^52^ v49, mouse GEO Samples to mm10-2020-A and GEO Samples from other organisms to their annotated assemblies.

We considered a GEO Sample complete when its mapper run succeeded, its matrix, feature and barcode files contained non-zero counts and its mapping summary was present (Supplementary Note 4; Supplementary Table 2). For each GEO Sample with a matrix, we assigned an organ from its GEO record at the organ level of UBERON^53^.

To compare matrix-generation rates (Extended Data Fig. 2e), we stratified the 1,086 projects within scope, including those without a matrix, by organism, platform, organ system and single-cell versus single-nucleus assay. We computed Wilson 95% confidence intervals and compared groups using a χ² statistic, with *P* values from 20,000 permutations of the projects’ group labels.

### The UniScFlow-2025FH resource

We applied the selection of UniScFlow-2024 to projects whose raw data first became public between January and June 2025: 994 projects (Supplementary Table 2c). They were mapped with the same references and judged complete by the same criteria. For eight organisms without a prepared reference, we added references from the same sources (Supplementary Note 4).

### SRAgent–scRecounter on the same projects

scRecounter (commit 92891ee) is the read-processing stage of the SRAgent–scRecounter pipeline underlying scBaseCount^11^. We ran it unmodified on the experiments of the 53,944 GEO Samples that UniScFlow had selected for mapping in the 1,098 UniScFlow-2024 projects; for Smart-seq2, 20 randomly chosen experiments per project were used, or all when fewer (Supplementary Note 5). We considered a project to have reached the mapping stage when scRecounter completed STAR parameter selection for at least one experiment. Projects that scRecounter could not run, mostly because scBaseCount has no reference for their organism, were counted as not reaching the mapping stage.

We compared the paired outcomes using the two-sided exact McNemar test^54^, across all 1,098 projects and across the 1,014 from organisms supported by scBaseCount, counting UniScFlow only when it yielded a count matrix, a stricter criterion than reaching the mapping stage (Supplementary Table 2).

### Departures from the standard layout

We assigned each GEO Sample with a matrix to every kind of departure that UniScFlow resolved before mapping (Extended Data Fig. 3a; Supplementary Note 6). For Extended Data Fig. 3b, we measured the proportion of reads entering the matrix under fixed settings and under the settings recorded by UniScFlow, using the same stubs: the first 10,000 reads of each input file.

### Companion-library audit

From the 12 January 2026 release of scBaseCount, we randomly selected 100 human and mouse libraries whose deposit records declared a V(D)J, feature-barcode, antibody, hashtag, CMO or CRISPR-guide library and whose scBaseCount matrices had a median below 200 genes per cell, and ran UniScFlow on each (Supplementary Note 5).

### Aging mouse brain atlas

We identified studies from the GEO survey of 22 May 2026 and by searching PubMed, Europe PMC, GEO DataSets and other public repositories (Supplementary Note 7). We included a study if it profiled gene expression in mouse central nervous system tissue by sc/snRNA-seq, contained at least two wild-type or control mice of young adult age (1.5–6.5 months) and two aged at least 18 months, and had public raw reads from a platform supported for automatic mapping. Thirty-six studies met these criteria. In the analyses, young mice were 2–6 months old and old mice at least 18 months (Fig. 3b).

We reprocessed these studies from raw reads with UniScFlow, using STARsolo 2.7.10b and the 10x Genomics mm10-2020-A reference. The aging-gene, ambient-RNA and single-cell–single-nucleus analyses below used GeneFull counts for all samples.

We scored doublets per capture with scDblFinder^55^ and removed them after reviewing their lineage programs. To annotate cell types, we mapped cells to the Allen whole mouse brain taxonomy^56^ with MapMyCells, assigned each Leiden^57^ cluster of a study its majority label and verified the labels against marker genes (Extended Data Fig. 4b). Integration with scVI^58^ was used for display only. We also recorded which samples were already present in scBaseCount or CELLxGENE (Supplementary Note 7).

For Fig. 3d, we compared the share of each cell type among the cells of each sample or Allen library not sorted for a cell type, using one-sided Mann–Whitney tests with Benjamini–Hochberg correction^59^ (Supplementary Note 7).

### Cross-study aging analysis

The meta-analysis included 295 eligible samples from young or old mice across 34 studies, of which 291 passed quality control (141 young and 150 old). We included untreated mice and the control mice of intervention studies (Supplementary Note 7). We used ambient-RNA-corrected counts for droplet samples (CellBender; see ‘Ambient RNA’) and the original counts for Smart-seq2 cells. For each cell type, we aggregated counts per sample (pseudobulk) and retained samples with at least 20 cells of that type, using one region per study. For B cells and macrophages, we aggregated only the subtyped cells of these samples (Fig. 4).

We analyzed each study separately with edgeR and limma^60–63^ (filterByExpr, TMM, voom and an empirical Bayes linear model on age group, sex and recorded batch). A study contributed when it had at least two samples per age group, and a cell type was tested when at least two studies contributed. Study estimates were combined by fixed-effect meta-analysis with inverse-variance weights.

To calibrate significance, we permuted age labels within each study 1,000 times, within sex × batch strata, retained only permutations that were not near-copies of the true labels and repeated the entire analysis for each permutation (Supplementary Note 7). We adjusted permutation *P* values with the Benjamini–Hochberg procedure within each cell type and defined aging genes at FDR < 0.05.

In robustness analyses, we capped each study’s share of the fixed-effect weights at 50% (Extended Data Fig. 5a) and repeated the analysis using only the eligible samples already present in scBaseCount or CELLxGENE (Fig. 3e; Supplementary Note 7).

For the Allen aging atlas, we used libraries prepared without fluorescence-activated cell sorting (FACS) enrichment, because FACS enrichment was confounded with age, and analyzed their pseudobulk samples with limma. We measured agreement by the Spearman correlation of log₂ fold changes and the proportion of genes with the same direction, among genes with FDR < 0.05 in both atlases (Fig. 4a). We considered a cell type underrepresented in the Allen aging atlas when its mapped subclasses contained fewer than 5,000 cells, or none (Fig. 3d,e); seven such cell types were testable here.

To summarize the aging signatures by pathway, we ranked all tested genes in each cell type by the signed normal quantile of their within-study permutation *P* value (sign of the fixed-effect estimate; ties broken by the fixed-effect *z*) and ran preranked gene set enrichment analysis^64^ (fgsea^65^ 1.28) on the MSigDB^66,67^ 2024.1 mouse Hallmark, Gene Ontology^68^ biological process and Reactome^69^ gene sets of 15–500 genes, with Benjamini–Hochberg correction within each collection and cell type (adjusted *P* < 0.05). Pathways with positive and negative enrichment scores were mapped separately: pathways were linked when their gene sets overlapped (Jaccard index ≥ 0.1; ≥ 0.25 between clusters in the maps), grouped by Leiden clustering^57^ and labeled from their member pathways and leading-edge genes; up to six clusters of at least two pathways are shown per map in Fig. 4b–e and the five largest in Extended Data Fig. 5b–k, and every cluster in Supplementary Table 5.

### B cells at the brain borders

B-cell aging was testable in two studies, one profiling dura^32^ and the other brain and leptomeninges (Extended Data Fig. 6c). We embedded their 5,465 B cells using highly variable genes without immunoglobulin, mitochondrial and ribosomal-protein genes, aligned the studies with Harmony^70^ and clustered the cells with the Leiden algorithm^57^ into 14 clusters (Supplementary Note 7). We annotated the clusters with literature markers as eight subtypes (Supplementary Table 4) and excluded one unresolved and two doublet-like clusters (238 cells). Across samples, we tested the shares of developing B cells (pro-B, pre-B, immature and transitional), age-associated-like B cells and plasma cells using a linear model of the logit share on study and age group.

To distinguish changes in subtype composition from within-cell expression changes, we re-estimated aging genes from the subtyped B cells using the cross-study analysis above: with all subtypes, with subtypes excluded, and within mature naive or developing B cells alone. As a control for the loss of cells, we removed the same number of randomly selected cells from each sample (Extended Data Fig. 6d; Supplementary Note 7).

### Macrophages at the brain borders

We analyzed the 8,795 macrophages from the 33 samples (21 young and 12 old) of the five studies that contributed to the macrophage aging analysis, using ambient-RNA-corrected counts and the procedure applied to B cells. Of the 11 clusters, we annotated eight with literature markers as seven border-associated macrophage (BAM) subtypes (Supplementary Table 4) and excluded one microglia-like and two doublet-like clusters (115 and 388 cells). We tested per-sample shares as for B cells, with Benjamini–Hochberg correction across the seven subtypes; the *P* values for the MHC-II-high and pooled MHC-II-low groups (Fig. 4i) are unadjusted. We also identified MHC-II-high macrophages without clusters in our atlas and in the Allen aging atlas (Supplementary Table 4).

We re-estimated aging genes from the subtyped macrophages using the cross-study analysis above: with all subtyped macrophages and after excluding MHC-II-high BAMs, the subtype whose share increased with age. The control for the loss of cells was as for B cells (Extended Data Fig. 6h; Supplementary Note 7).

### Ambient RNA

We removed ambient RNA with CellBender (version 0.3.2)^14^ from the 239 droplet samples of the meta-analysis, starting from their unfiltered raw-droplet matrices (false-positive rate 0.01, 150 epochs, droplets with at least five UMIs). The unit of analysis was the pseudobulk of one cell type in one sample, with at least 20 cells. Units were pooled for each cell type and technology. We defined the ambient share of a gene as the fraction of its raw counts removed by CellBender and considered genes with at least 50 raw counts expressed. Each gene was assigned to its highest-expressing cell type after correction (Supplementary Note 7).

We compared the ambient fraction of single-cell and single-nucleus units (excluding Multiome) with a linear model on ranks, with cell type as a covariate and standard errors clustered by study. To determine the composition of ambient RNA (Fig. 5b), we assigned the removed counts of each unit to the source lineage of each gene and averaged the lineage shares within each study. We compared single-cell and single-nucleus studies (excluding Multiome) using Mann–Whitney tests across studies with Benjamini–Hochberg correction, in cell types with at least three studies per technology.

To assess the effect of correction on aging genes, we performed the same aging analysis on identical units before and after correction (Fig. 5c; Supplementary Tables 4 and 5). We also examined the aging genes reported for the Allen aging atlas in our single-cell ambient map (Extended Data Fig. 7b; Supplementary Note 7).

### Human brain nuclei

We reprocessed 11 human brain single-nucleus studies from raw reads with UniScFlow 1.0.0, using STARsolo 2.7.10b and GRCh38 with the GENCODE v49 annotation, and used GeneFull counts as for the mouse atlas (Supplementary Table 3). Nine studies were single-nucleus RNA-seq and two were 10x Multiome, for which we used the gene-expression libraries (Supplementary Note 9).

Cell types were annotated on GeneFull counts without ambient-RNA removal, by reference mapping with review of each cluster (Extended Data Fig. 7d). We grouped the labels into seven classes: excitatory neurons, inhibitory neurons, astrocytes, oligodendrocytes, OPCs, microglia and perivascular macrophages (PVMs), and vascular cells. Nuclei without a resolved class were not considered a candidate source of ambient RNA and were excluded from the aging analysis. We obtained donor age, sex, diagnosis and postmortem interval from the GEO records and the depositors’ public metadata. The integrated UMAP in Fig. 5d is for display only.

### Ambient RNA in human nuclei

We ran CellBender on the unfiltered raw-droplet matrix of every library with the same version and settings as for mouse (see ‘Ambient RNA’). Units, expressed genes, ambient shares, the source of each gene and the composition of the removed counts were defined as in mouse, with a library in place of a sample and with neurons, the oligodendrocyte lineage, astrocytes, myeloid cells and vascular cells as source lineages (Supplementary Note 9).

To compare species (Fig. 5e), we recounted the mouse single-nucleus profiles with the seven classes resolved in both species, pooling microglia with macrophages, and endothelial cells, pericytes, smooth muscle cells and fibroblasts as vascular cells, and assigned the source of each gene among these classes as above. For each class and source lineage, we averaged the share of the removed counts within each single-nucleus study (excluding Multiome) and correlated the study means between species (Pearson) across combinations with at least three studies in each species, excluding own lineages that are zero by construction.

### Human aging analysis

We tested age effects within each study on donor × cell-type pseudobulks, before and after correction on identical units, as in the mouse analysis with the following differences. We summed the libraries of each donor, retained units with at least 10 nuclei and used one region per study and cell type. Age was modeled as a continuous variable (log₂ fold change per 10 years), with sex and library chemistry as covariates where they varied, and a study contributed when it had at least six donors spanning at least 10 years. Voom used no sample quality weights, and permutations shuffled ages within sex × chemistry strata (Supplementary Note 9).

The main analysis was restricted to donors without a neurological or psychiatric diagnosis, to match the disease-free mouse atlas: 198 donors aged 17–100 years in 9 studies (Supplementary Note 9). Per cell type, 6–9 studies and 114–179 donors contributed for neurons, astrocytes, oligodendrocytes and OPCs, 3 studies and 33 donors for microglia and PVMs, and 2 studies and 17 donors for vascular cells.

### Single-nucleus and single-cell comparison

We compared single-nucleus (including Multiome) and single-cell profiles within each cell type, treating studies as replicates. We used the ambient-RNA-corrected GeneFull counts of the droplet samples of the meta-analysis, processed with the same reference and settings for both technologies. For each study and technology, we computed the mean log₂(CPM + 1) of each gene across samples (CPM, counts per million). Cell types with at least two studies per technology were compared using Welch’s *t*-test across studies, with Benjamini–Hochberg correction. Because CPM values are relative, we subtracted from each difference the median difference across the expressed genes of the cell type. We considered a gene different between technologies when this relative difference was at least twofold and FDR < 0.05.

For each gene class, we took the mean log₂(CPM + 1) of its genes minus that of all expressed genes in each study and tested these values in the same way (Extended Data Fig. 8b). The genes examined in every cell type (Fig. 6c) were taken from MSigDB gene sets and the literature, and the marker and state genes of each cell type from the literature (Extended Data Fig. 9; sources in Supplementary Table 4). For gene sets, we ranked the expressed genes of each cell type, excluding those at least fourfold higher in another cell type, by their Welch *t* statistic made relative to the median expressed gene, and ran preranked gene set enrichment analysis on the MSigDB 2024.1 mouse collections as for the aging pathways^66^. Gene sets with adjusted *P* < 0.05 in at least one cell type were mapped separately for each direction as for the aging pathways (Fig. 6b; Extended Data Fig. 8c,d; Supplementary Table 5).

We repeated the comparison with each laboratory left out (Extended Data Fig. 8a) and, for the one study profiling shared cell types with both technologies, compared its within-study differences with the cross-study differences recomputed without it (Spearman correlation; Supplementary Table 4; Supplementary Note 7).

### Statistics

Tests were two-sided, except for the one-sided comparison of cell-type shares with the Allen aging atlas. Permutation *P* values were computed^71^ as (b + 1)/(B + 1), where B is the number of null statistics of a cell type, pooled across genes and permutations, and b is the number at least as large as the observed statistic. Software versions are listed in Supplementary Note 8.

### Ethics

This study analyzed only publicly available, de-identified data from public repositories. No new human or animal samples were collected, and no ethics approval was required.

### Use of AI

Claude Code (Anthropic) was used for occasional coding assistance and language editing. The authors take full responsibility for the content and integrity of this work.

## Data availability

Raw and filtered count matrices (Gene and GeneFull), mapping summaries and per-sample provenance for UniScFlow-2024, UniScFlow-2025FH and both atlases (63,555 samples from 1,962 projects), together with the atlas cell annotations, CellBender outputs, pseudobulk matrices and analysis results, are available from CellHarbor (https://neuroinformatics-fileserver.kuhp.kyoto-u.ac.jp/cellharbor/) and deposited in BioStudies (S-BSST3594); access is currently limited to editors and reviewers and will be opened upon publication. The aging signatures, ambient-RNA estimates and the single-nucleus and single-cell reference table are also provided in Supplementary Table 5. Raw data are available from GEO, SRA and ENA; the accession of every sample is included in the per-sample provenance (CellHarbor; BioStudies S-BSST3594).

## Code availability

UniScFlow is available at https://github.com/KazutoTsukita/uniscflow under the BSD 3-Clause license. Version 1.0.0 is archived at Zenodo (https://doi.org/10.5281/zenodo.24828961) together with the analysis code for this paper; access to the archive is currently limited to editors and reviewers and will be opened upon publication. The UniScFlow 1.0.0 source code, the analysis code and a command builder are also provided at https://neuroinformatics.kuhp.kyoto-u.ac.jp/review/uniscflow/, with access likewise limited until publication.

## Acknowledgements

This research used the supercomputer system of Academic Center for Computing and Media Studies, Kyoto University. Computation time was provided by the SuperComputer System, Institute for Chemical Research, Kyoto University. We thank the many researchers who deposited their data in GEO, SRA and ENA and the teams that maintain these archives; this work rests on their openness. We thank the Allen Institute for Brain Science for making its aging mouse brain atlas openly available, which provided an independent, high-quality reference for the comparisons in this study. This work was supported by JST Moonshot R&D [JPMJMS2024], JST FOREST Program [JPMJFR265E], JSPS KAKENHI [JP22K18178] and AMED [JP26ek0109902h0001, JP26wm0625314h0003 and JP26wm0625514h0003].

## Author contributions

K.T. conceived the study, developed UniScFlow, performed the analyses, made the figures and wrote the manuscript. A.K., T.T. and K.K. contributed to the interpretation of the data. T.M., H.Y., R.T. and R.M. supervised the study. K.T., T.T., T.M., K.K., H.Y., R.T. and R.M. acquired funding. All authors critically reviewed and edited the manuscript and approved the final version.

## Extended Data figure legends

**Extended Data Fig. 1.**
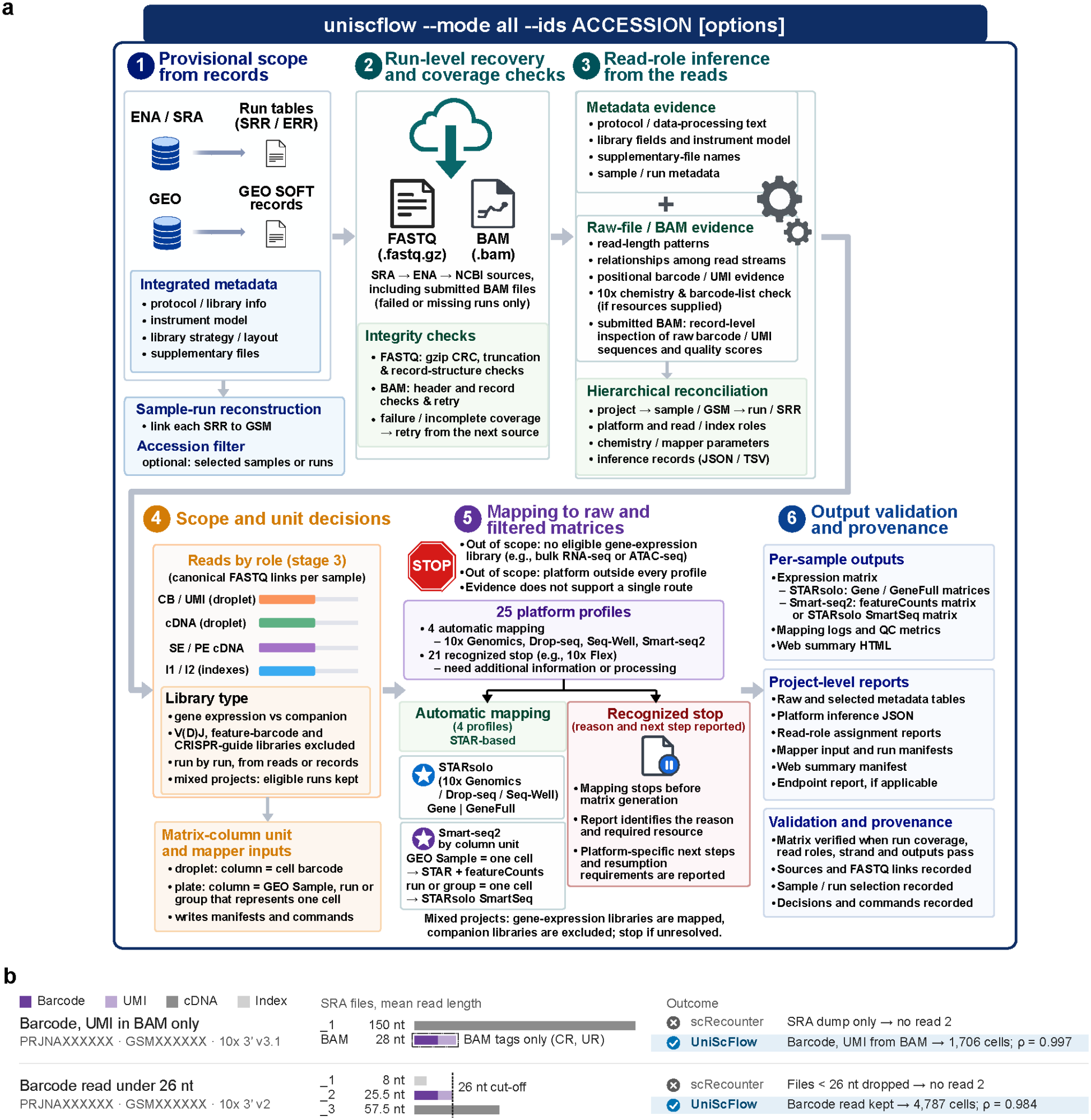
The UniScFlow workflow in detail and deposits on which the closest comparator stops. **a**, The six stages of Fig. 1b: what each stage reads, checks and decides, and what it writes. CB, cell barcode; SE and PE, single- and paired-end; I1 and I2, index reads; GSM, GEO Sample; SRR and ERR, SRA and ENA runs; QC, quality control; UMI, unique molecular identifier. **b**, Two development deposits (one GEO Sample each) on which SRAgent–scRecounter stops and UniScFlow maps (Methods; accessions masked in this preprint). Middle, the files as written by SRA (_1–_3), drawn to scale by mean read length and colored by the read role assigned by UniScFlow; dashed outline, barcode and UMI in the CR and UR tags of the submitted BAM file; dashed line, the read length that scRecounter requires. Right, the rule that stops scRecounter, from its logs, and the UniScFlow result; ρ, Spearman correlation with the author-provided matrix from the same library, as in Fig. 1d. The cell barcodes are complete in both deposits.

**Extended Data Fig. 2.**
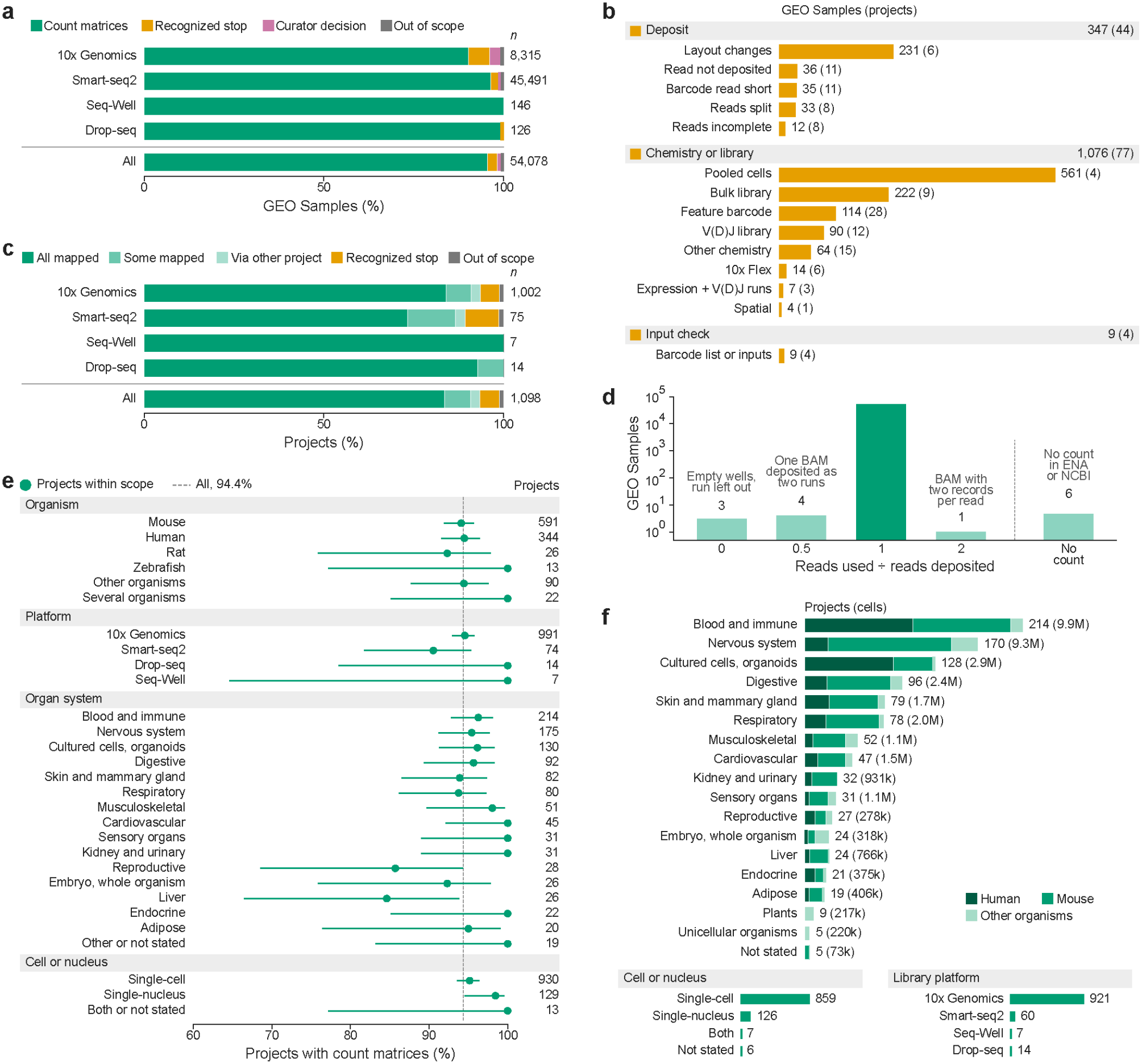
The UniScFlow-2024 resource in detail. **a**, Endpoint of every GEO Sample of the 1,098 projects of Fig. 2c, by platform (*n*, GEO Samples): the 53,944 GEO Samples queued for mapping and 134 out of scope (54,078 in all); curator decision, stopped or excluded by a curator (Supplementary Note 4). **b**, Reasons for stopping of the 1,432 GEO Samples with a recognized stop, grouped as in Fig. 2c and by input check; in parentheses, projects. **c**, Outcome per project. **d**, The 51,874 GEO Samples with a matrix by the ratio of the reads entering the mapper to the deposited reads (Methods); *y* axis, log scale. **e**, Share of projects with count matrices among the 1,086 projects within scope, by organism, platform, organ system and single cell or single nucleus (the 14 projects without a matrix whose records assign neither are not shown in the last two): dots, shares; bars, Wilson 95% confidence intervals; dashed line, all projects. **f**, The 998 projects with a matrix of their own by organ system (UBERON) or sample type and by organism, with cells; below, by single cell or single nucleus and by library platform identified from the reads. A project is counted in each of its systems and platforms.

**Extended Data Fig. 3.**
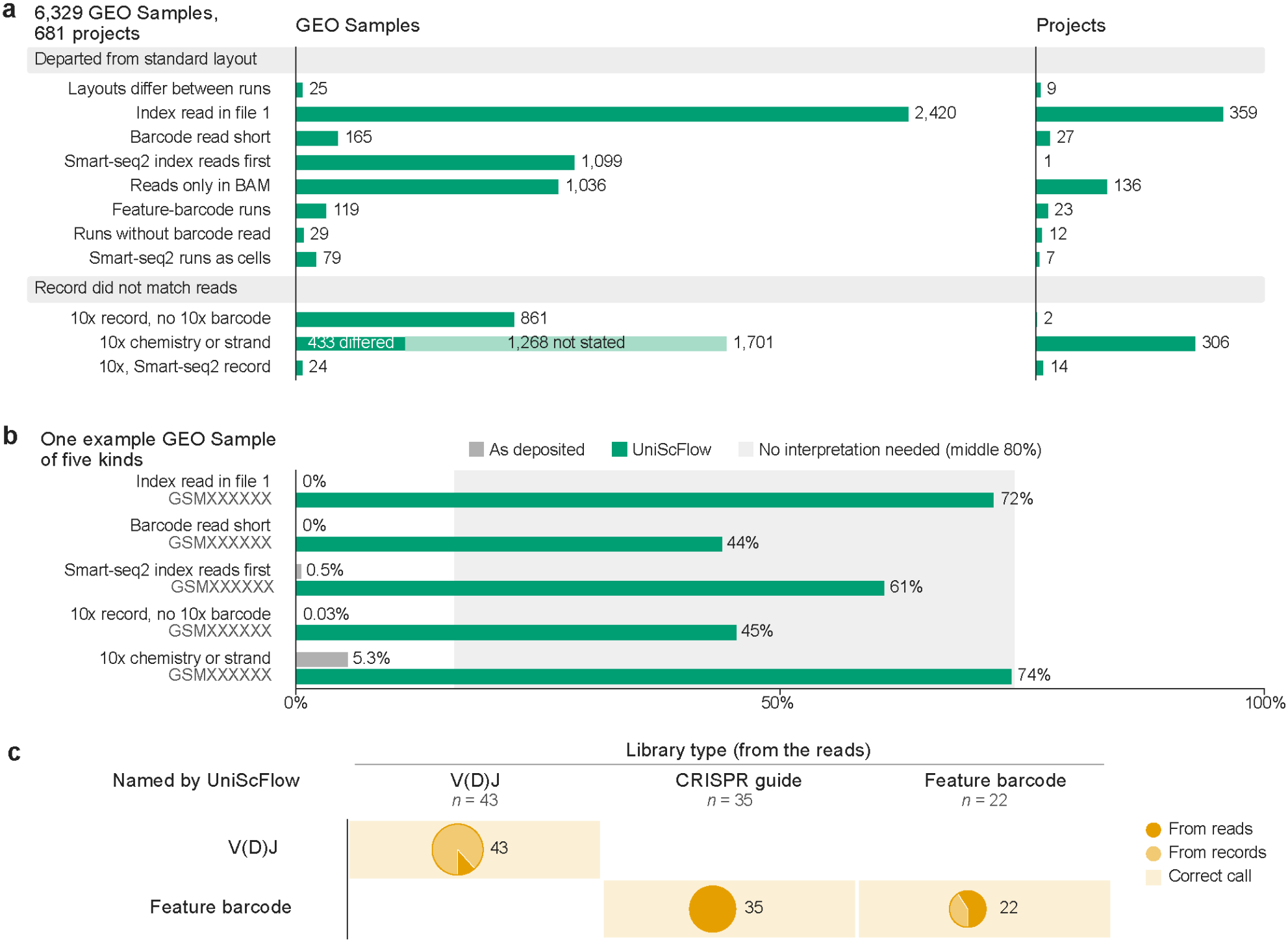
Departures from the standard layout and companion libraries resolved by UniScFlow in public deposits. **a**, Departures resolved before mapping among the 51,874 GEO Samples with a matrix: GEO Samples and projects of each kind (a GEO Sample can be of several kinds); top left, at least one kind; light bar, chemistry or strand not stated in the records; 10x record, no 10x barcode, libraries recorded as 10x Genomics whose reads carry no 10x cell barcode. **b**, Share of reads in the count matrix for one GEO Sample of each of five kinds (accessions masked in this preprint), with the files and records as deposited (gray) and with UniScFlow (green); shaded, middle 80% of 2,264 10x Genomics GEO Samples (268 projects) that required no interpretation. For one-cell GEO Samples, reads assigned to genes. **c**, Library type from the reads (columns; Supplementary Note 5) versus the type identified by UniScFlow (rows) for the 100 libraries of Fig. 2e (37 projects): circle area and number, libraries identified from the reads (dark) or the deposit records (light); shaded, correct (CRISPR guide libraries count as feature-barcode libraries). Supplementary Table 1.

**Extended Data Fig. 4.**
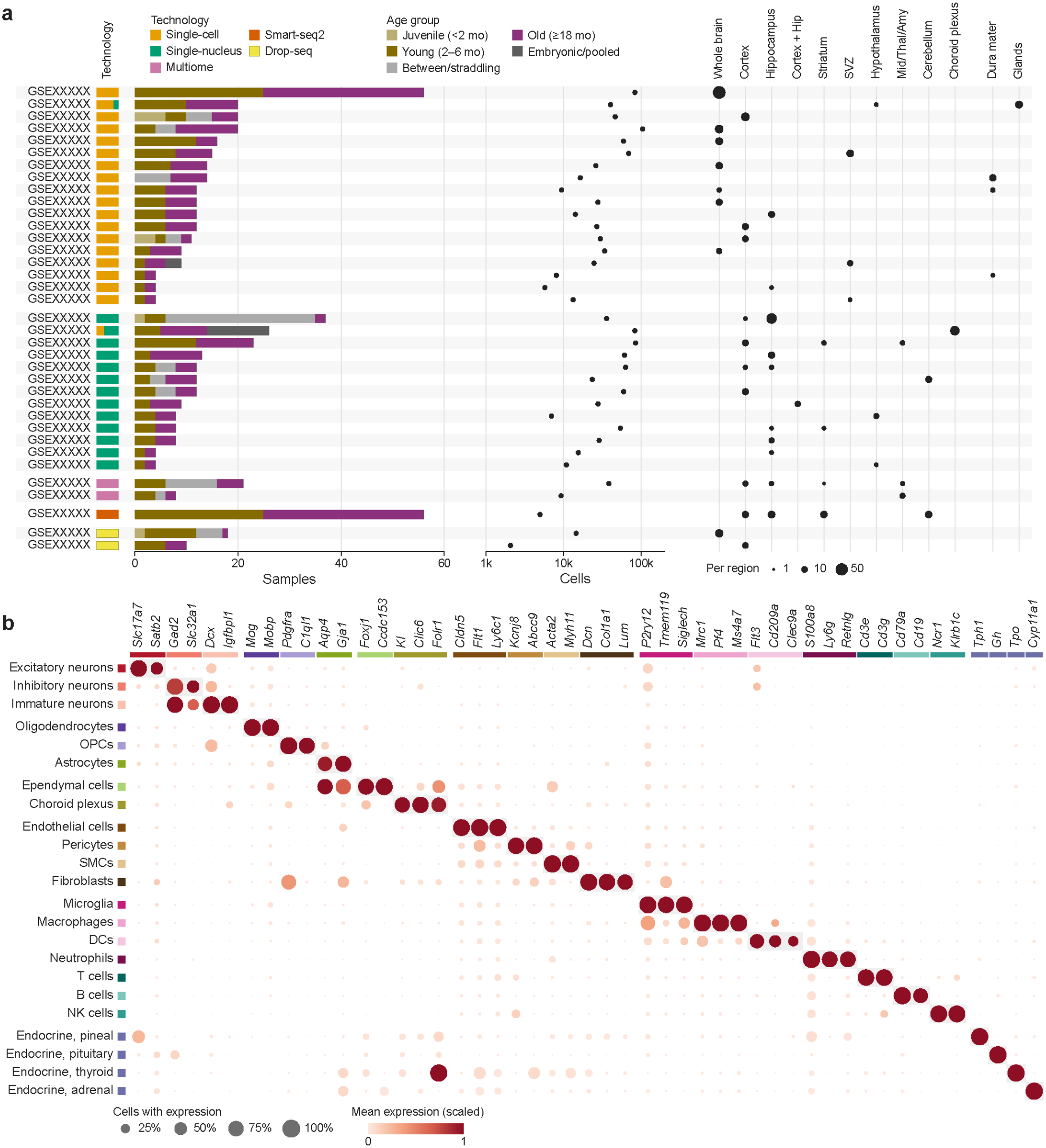
Overview of the aging mouse brain atlas. **a**, The 36 studies (rows, accessions masked in this preprint; Supplementary Table 3): technology (strip; several technologies split in proportion), samples by age group (as in Fig. 3b), cells (log scale) and regions sampled (dot area, samples). Whole brain, whole brain or forebrain; Cortex + Hip, cortex and hippocampus; SVZ, subventricular zone; Mid/Thal/Amy, midbrain, thalamus and amygdala. **b**, Marker genes of the cell types of Fig. 3a (1,250,643 cells; gland endocrine cells by gland): dot size, share of cells with detected expression; shade, mean expression scaled per gene; markers from the literature (Supplementary Table 4).

**Extended Data Fig. 5.**
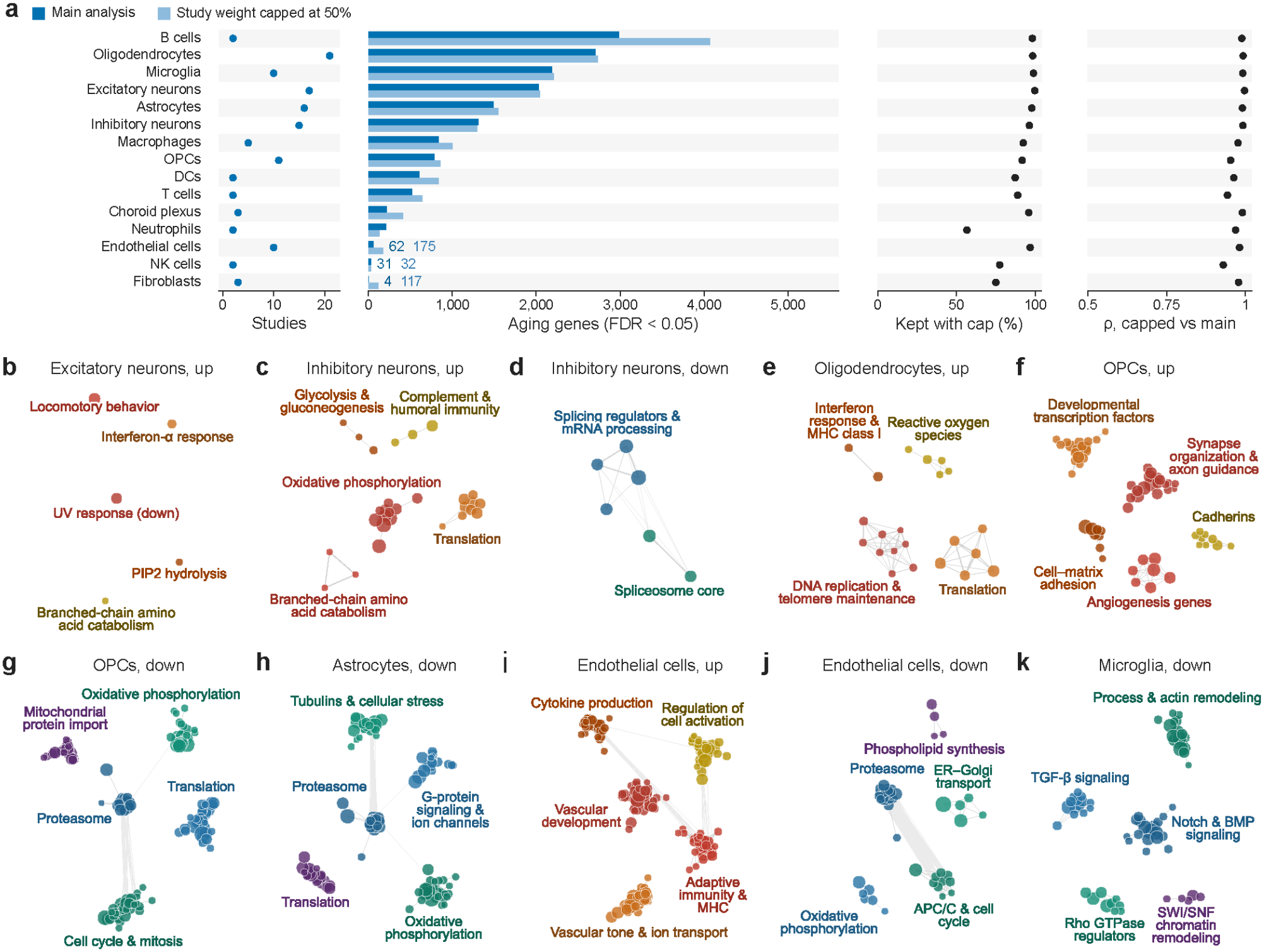
The aging analysis in detail. **a**, The main analysis (dark blue) and the same analysis with the weight of any one study capped at 50% (light blue), in 15 cell types: studies, aging genes (permutation FDR < 0.05), share of the main-analysis aging genes kept with the cap, and Spearman ρ of gene-wise *z*-scores between the two. **b**–**k**, Pathway maps not shown in Fig. 4b–e, drawn as there: excitatory neurons up (**b**), inhibitory neurons up (**c**) and down (**d**), oligodendrocytes up (**e**), OPCs up (**f**) and down (**g**), astrocytes down (**h**), endothelial cells up (**i**) and down (**j**) and microglia down (**k**); up to five clusters per map; single pathways in **b** (Supplementary Table 5). APC/C, anaphase-promoting complex/cyclosome; SWI/SNF, switch/sucrose non-fermentable.

**Extended Data Fig. 6.**
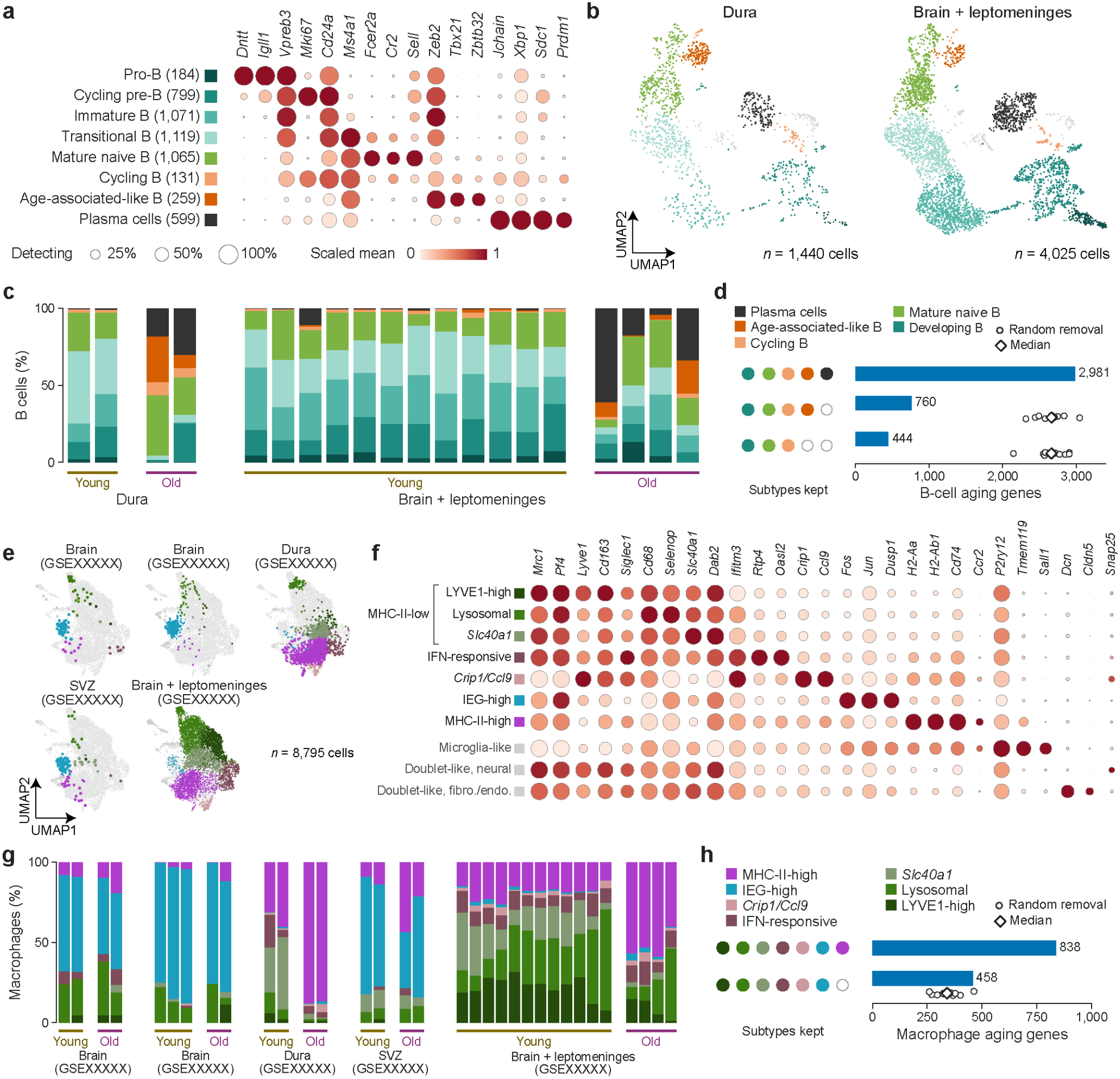
B cells and macrophages at the brain borders in detail. **a**, Marker genes of the eight B-cell subtypes of Fig. 4f (cells in parentheses): dot size, share of cells with detected expression; shade, mean expression scaled per gene; markers from the literature (Supplementary Table 4). **b**, The UMAP of Fig. 4f by study; gray, unresolved or doublet-like. **c**, Subtype shares in each of the 20 libraries by study and age; dura, two libraries per age, each pooling five mice. **d**, B-cell aging genes (FDR < 0.05, as in Fig. 3e) of the 5,227 subtyped B cells, after excluding the subtypes marked by open dots (filled dots, subtypes kept) or the same number of randomly selected B cells from each library (circles, ten draws; diamonds, medians). Developing B, pro-B to transitional B. **e**, The UMAP of the 8,795 border-associated macrophages (BAMs) of Fig. 4h by study (accessions masked in this preprint); light gray, all macrophages. Three flagged clusters (microglia-like, 115 cells; doublet-like, 388) are not in **g**, **h** and Fig. 4i. **f**, Marker genes of the seven subtypes and the flagged clusters, as in **a**. **g**, Subtype shares among the subtyped macrophages of each of 33 libraries by study and age. **h**, Macrophage aging genes (FDR < 0.05) of the subtyped macrophages, after excluding MHC-II-high BAMs (open dot) or the same number of randomly selected cells from each library (circles, ten draws; diamond, median). Colors in **b**–**d** as in **a**, in **e**, **g** and **h** as in **f**. MHC-II, major histocompatibility complex class II; IEG, immediate-early gene; IFN, interferon; SVZ, subventricular zone; fibro./endo., fibroblast and endothelial.

**Extended Data Fig. 7.**
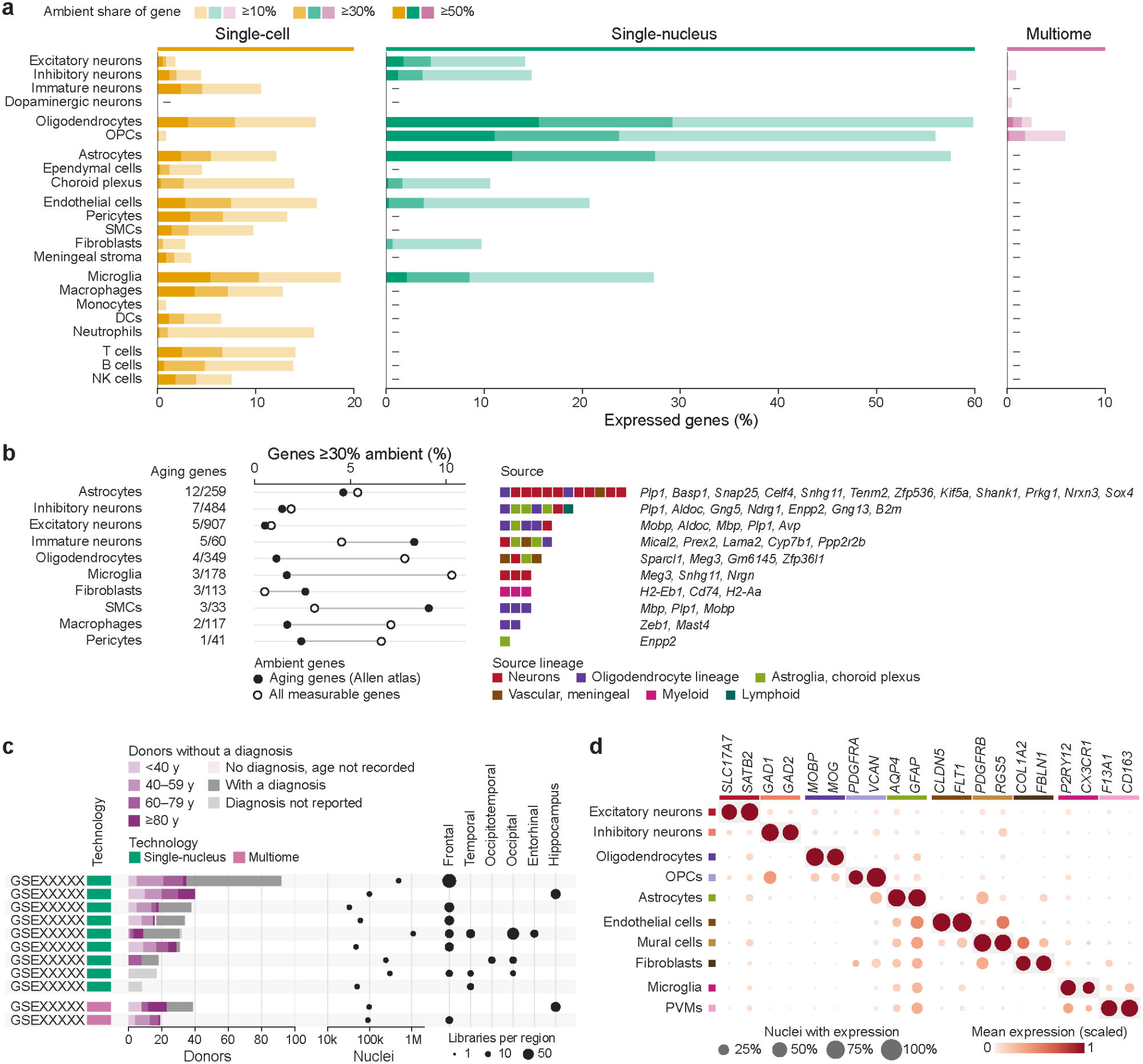
Ambient RNA in detail and the human brain nuclei. Ambient RNA, the counts removed by CellBender; units and source lineages as in Fig. 5. **a**, The 35 combinations of cell type and technology with ≥5 units, including five Multiome: share of expressed genes (≥50 raw counts) with at least 10%, 30% and 50% of their counts ambient (light to dark); –, fewer than five units. **b**, Aging genes reported for the Allen aging atlas and covered by the single-cell ambient map (2,839 gene–cell-type pairs): per cell type with at least one such gene, aging genes with at least 30% of their counts ambient over the aging genes covered; dots, the share among these aging genes and among all measurable genes; squares, one per gene in order of ambient share, colored by source lineage, with the genes named (Supplementary Table 5). **c**, The 11 human studies (rows, accessions masked in this preprint, grouped by technology and ordered by donors; Supplementary Table 3): technology, donors without a neurological or psychiatric diagnosis by age and the other donors, annotated nuclei (log scale) and the brain regions sampled (dot area, libraries); y, years. Frontal, temporal, occipitotemporal, occipital and entorhinal, cortex. **d**, Marker genes of the cell types of the human brain nuclei of Fig. 5d (2,577,046 nuclei of 531 libraries), on counts without ambient-RNA removal: dot size, share of nuclei with detected expression; shade, mean expression scaled per gene; markers from the literature (Supplementary Table 4). DCs, dendritic cells; SMCs, smooth muscle cells; PVMs, perivascular macrophages.

**Extended Data Fig. 8.**
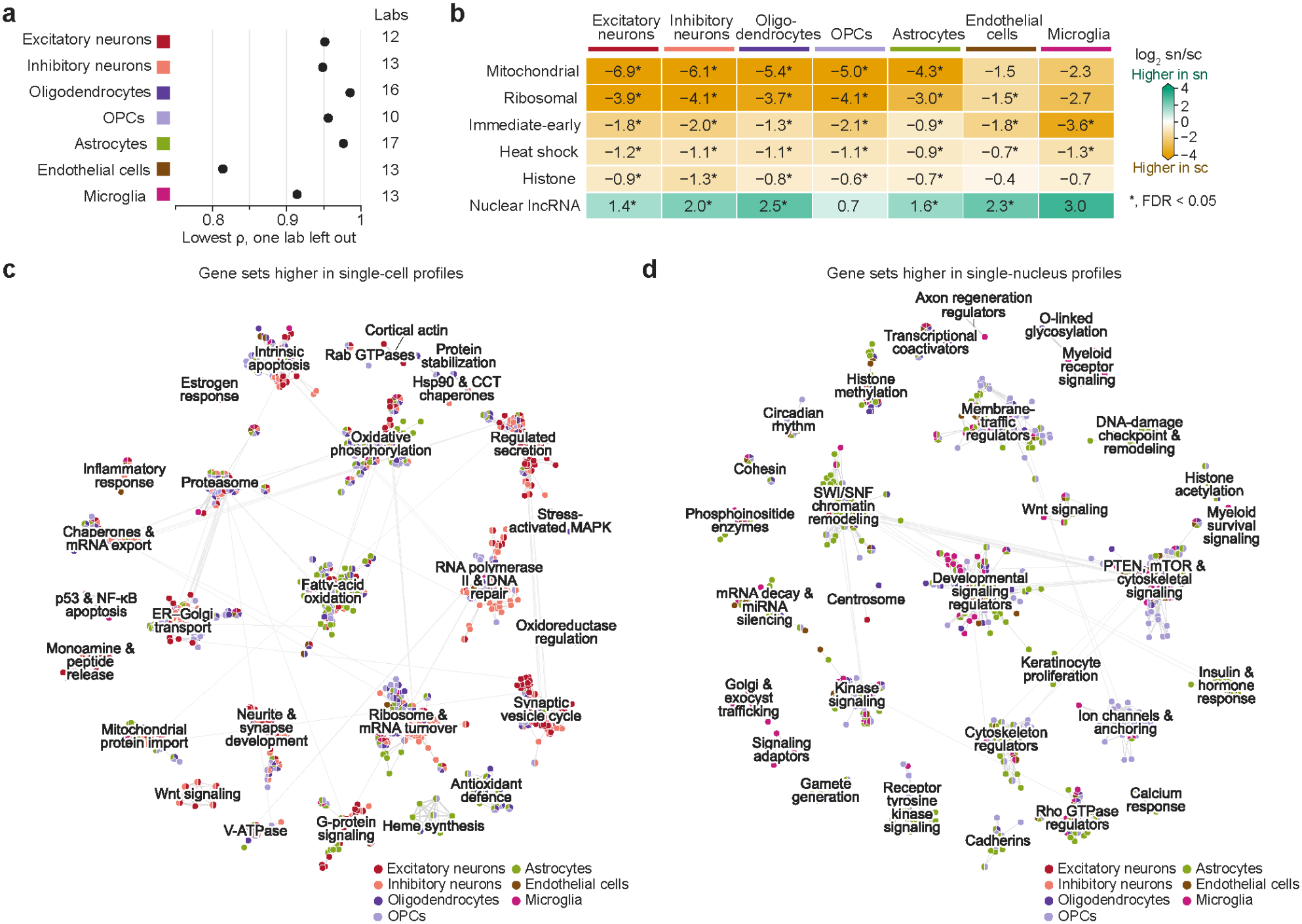
Single-nucleus and single-cell differences in detail. Studies, values and tests as in Fig. 6. sc, single-cell; sn, single-nucleus. **a**, Lowest Spearman correlation between the sn − sc differences of all expressed genes with one laboratory left out and with all laboratories; labs, laboratories. **b**, Selected gene classes (Supplementary Note 7): log₂ sn/sc of the class mean relative to all expressed genes; *, FDR < 0.05. **c**,**d**, Gene sets higher in sc (**c**; 953 sets) and in sn profiles (**d**; 738 sets) by preranked GSEA (adjusted *P* < 0.05; Methods): nodes, gene sets colored by cell type as in **a** (pie, several); lines, shared genes (Jaccard index ≥ 0.1); clusters of at least two sets, named as in Fig. 4b–e (Supplementary Table 5). GSEA, gene set enrichment analysis; lncRNA, long non-coding RNA; SWI/SNF, switch/sucrose non-fermentable.

**Extended Data Fig. 9.**
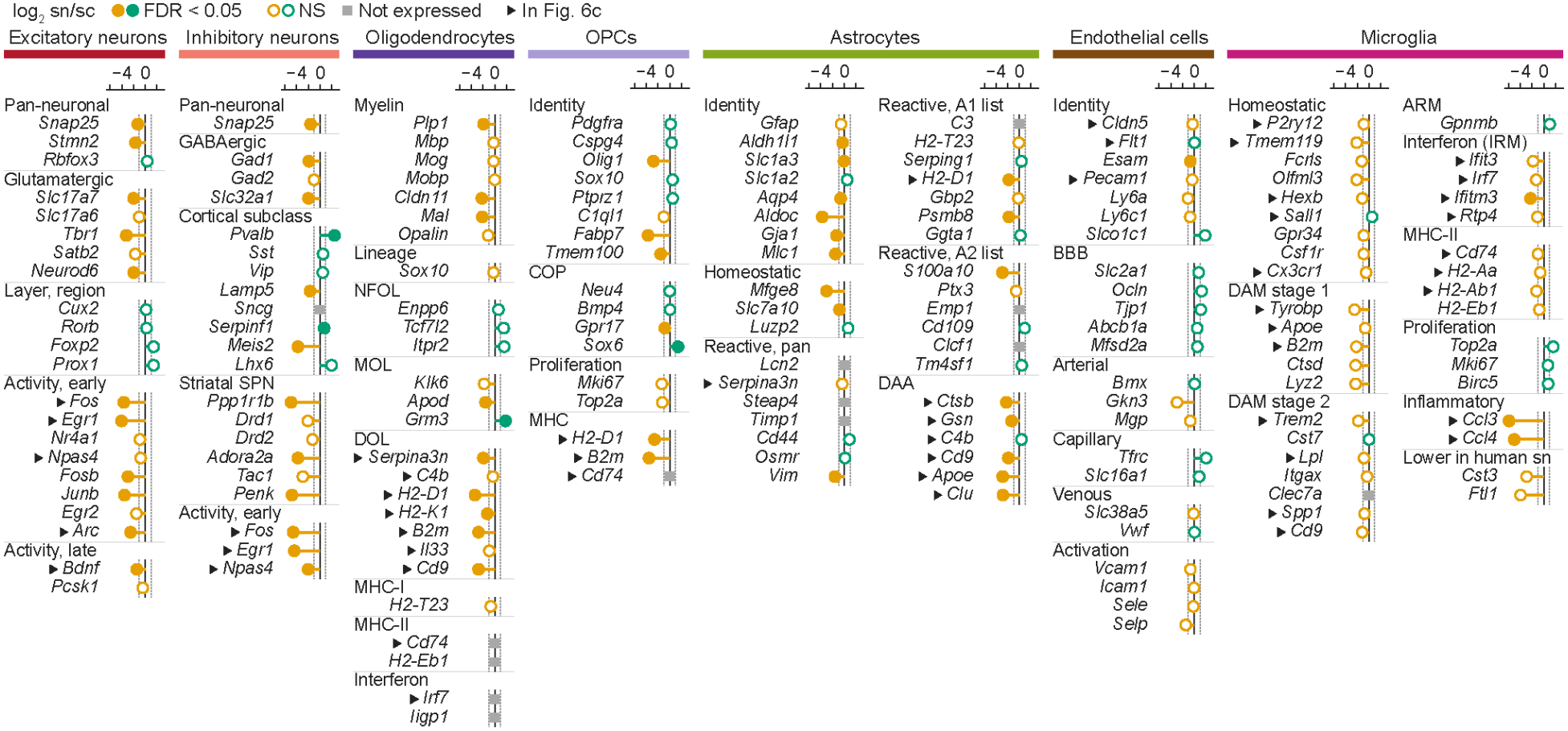
Marker and state genes in single-nucleus and single-cell profiles. Studies, values and tests as in Fig. 6. sc, single-cell; sn, single-nucleus. The 183 marker and state genes of seven cell types from the literature (Supplementary Table 4), grouped by cell type and state: relative log₂ sn/sc (orange, higher in sc; green, higher in sn); filled dots, FDR < 0.05; open dots, not significant (NS); gray squares, not expressed; dotted lines, twofold; triangles, genes in Fig. 6c. SPN, spiny projection neurons; NFOL, newly formed oligodendrocytes; MOL, mature oligodendrocytes; DOL, DAA and DAM, disease-associated oligodendrocytes, astrocytes and microglia; MHC, major histocompatibility complex; COP, committed oligodendrocyte precursors; BBB, blood–brain barrier; ARM, activated response microglia; IRM, interferon-responsive microglia.

**Extended Data Fig. 10.**
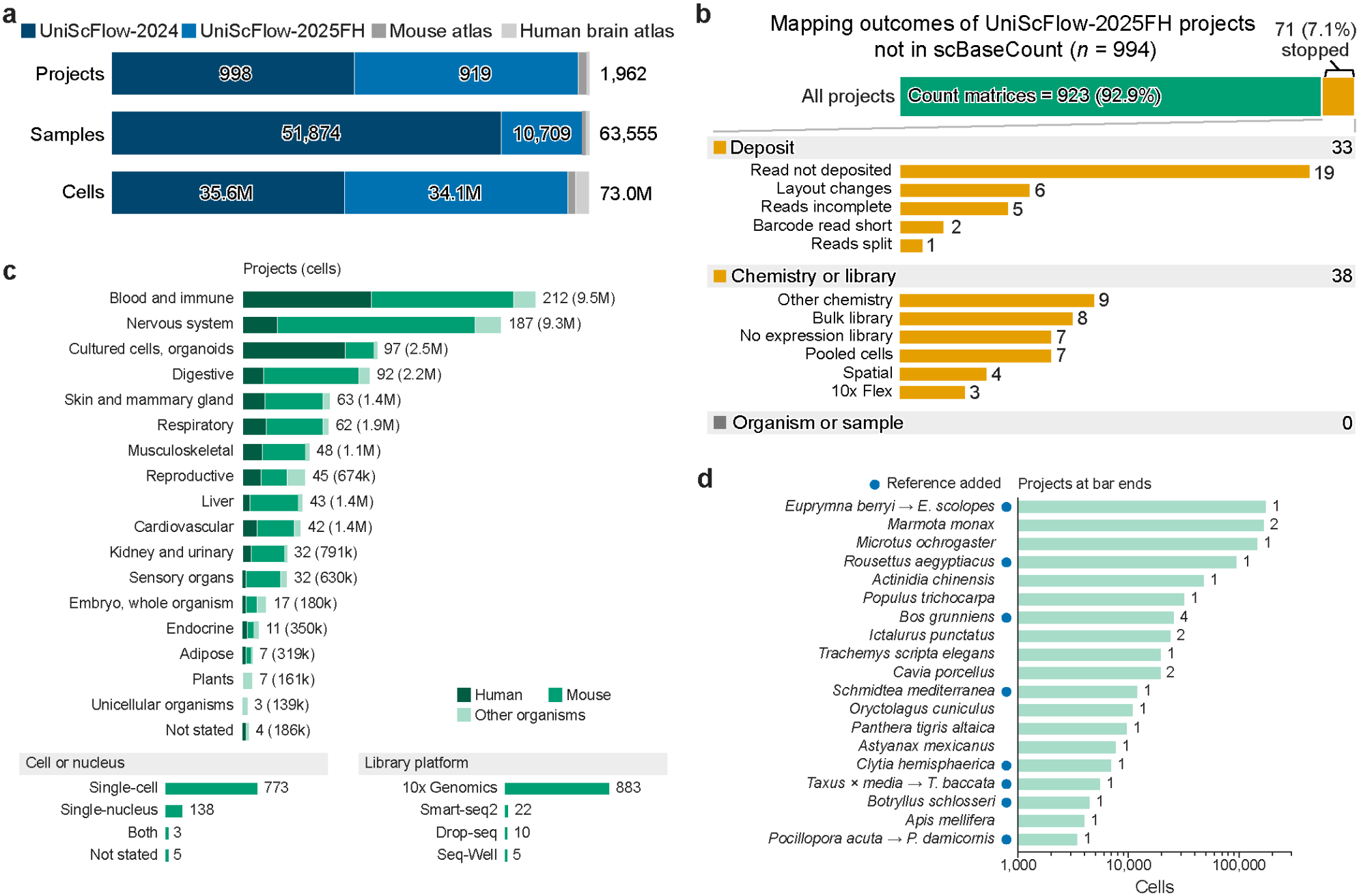
UniScFlow-2025FH and the released resource. **a**, Projects, samples and cells of the released resource by part, counting projects with a matrix of their own and each sample once: UniScFlow-2024 (998 projects, 51,874 samples, 35.6 million cells), UniScFlow-2025FH (919 projects, 10,709 samples, 34.1 million cells) and the samples of the mouse atlas (35 studies, 533 samples, 1.2 million cells) and the human brain atlas (10 studies, 439 samples, 2.1 million nuclei) not in either; totals at the right. **b**, Outcomes of the 994 projects not in scBaseCount whose raw data first became public in January–June 2025, drawn as Fig. 2c: count matrices (923; 4 of them through another project containing all their GEO Samples) or recognized stop, by reason (deposit, 33; chemistry or library, 38; organism or sample, 0). **c**, The 919 projects with a matrix of their own by organ system (UBERON) or sample type and by organism, with cells; below, by single cell or single nucleus and by library platform, as Extended Data Fig. 2f. A project is counted in each of its systems and platforms. **d**, Organisms of UniScFlow-2025FH not in UniScFlow-2024 or either atlas: cells, with projects at the bar ends; filled circles, references added for this release; arrows, the related species whose annotated assembly was used. The resource spans 77 organisms. Supplementary Table 2.

