## Supplementary Information for "UniScFlow interprets raw reads to enable ambient-RNA-corrected cross-study atlases from public single-cell RNA-seq"


#### Contents


Supplementary Note 1 | Panel assembly, read recovery, stream handling and the tools compared

Supplementary Note 2 | Cell-level agreement with author matrices

Supplementary Note 3 | Deposit surveys and the census

Supplementary Note 4 | The resource: classification, counting and checks

Supplementary Note 5 | SRAgent–scRecounter on UniScFlow-2024 and the companion-library audit

Supplementary Note 6 | Departures from a standard layout and the fixed settings of the examples

Supplementary Note 7 | Atlas construction and study-specific handling

Supplementary Note 8 | Software versions

Supplementary Note 9 | Human brain nuclei: studies, donors and analysis details

Supplementary Tables 1–5 (legends; the tables are provided as separate Excel files)

Supplementary References

#### Supplementary Note 1 | Panel assembly, read recovery, stream handling and the tools compared

Panels. We identified candidate GEO Series using single-cell and single-nucleus RNA-seq search terms combined with the data type 'expression profiling by high throughput sequencing', and reviewed their linked GEO Sample, SRA and ENA records[1–3]. We ran each validation project to completion on two or three of its GEO Samples and judged its endpoints on them: the lowest- and the highest-numbered eligible GEO Sample of its largest series and, for some projects, a third drawn with a fixed seed.

Workflow. UniScFlow stops a project before mapping when the ENA and NCBI SRA run lists of a selected experiment differ. A submitted BAM file is used only when it retains raw barcode and UMI tags and quality information; when one GEO Sample has both FASTQ and BAM inputs, UMIs are deduplicated across all its runs. The strand of a 10x library follows the orientation of its cDNA read in the chemistry definition and is confirmed by a probe mapping of up to 20,000 reads, in which at least 70% of gene-assigned reads must lie in the expected orientation. A Smart-seq2 GEO Sample that is one cell is processed with STAR[4] and featureCounts[5], and runs or groups that are cells with STARsolo[6] SmartSeq.

Tools compared. The 11 tools were ffq[7] 0.3.1, pysradb[8] 2.2.2, the SRA Toolkit[9] 3.4.1, nf-core/fetchngs[10] 1.12.0, nf-core/scrnaseq[10] 4.2.0, Cell Ranger[11] 7.1.0, STARsolo[6] (STAR 2.7.10b), kb-python[12] 0.30.2 and simpleaf[13] 0.30.0 (assessed together, as one tool), Celline[14] 1.1.0, SRAgent[15] (commit 67b60c2) and scRecounter[15] (commit 92891ee). The two further configurations were nf-core/fetchngs followed by nf-core/scrnaseq, and SRAgent followed by scRecounter, as in the scBaseCount pipeline; each step received the better mark of the two. For Extended Data Fig. 1b, we took the behavior of scRecounter from the logs of its runs.

#### Supplementary Note 2 | Cell-level agreement with author matrices

Before comparing a droplet sample with its author matrix, we confirmed that both came from the same library: we ranked the barcodes of the larger matrix by total counts, took as many as the smaller matrix had cells, and required at least half of the barcodes of the smaller matrix to be among them. We used GeneFull counts for nuclei, Gene counts for other barcode-based samples and featureCounts values for Smart-seq2, aligned genes by version-stripped Ensembl identifiers or symbols, and compared barcodes in canonical form (the last 12–28-nucleotide DNA token).

#### Supplementary Note 3 | Deposit surveys and the census

Queries. Both GEO DataSets queries were restricted to GEO Series of the type 'expression profiling by high throughput sequencing'. The first query (22 May 2026) used the terms "single cell", "single-cell", "single nucleus", "single-nucleus", scRNA-seq or snRNA-seq. The second query (7 November 2026) covered 1 January 2016 to 22 May 2026 with further terms ("single nuclei", "single-nuclei", snRNAseq, scRNAseq, snRNA, scRNA, nuclei, "10x Genomics", Chromium, Multiome, "Drop-seq" or "Smart-seq2").

Projects and routes. The first query supplied the series submitted to GEO in 2024–2025 (the survey) and in 2016–2023 (the census), and the second query added series that the first had not found; all were classified with the same criteria. We counted projects by BioProject (that of the GEO DataSets summary where the Series record names none) and did not count a SuperSeries of counted series. Where a project mixed platforms or library types, the least automated applicable endpoint governed. Projects whose records declare a 10x Multiome gene-expression library are outside the frame. We dated each experiment by its first listed run in the ENA read-run report, and searched both scBaseCount releases across all their organisms and feature tables.

Census. Census projects were assigned to automatic mapping by UniScFlow's metadata stage, which reads repository records but no reads; applied to the 3,033 candidates submitted to GEO in 2024, this stage agreed with the final classification of the survey for 2,716 of the 2,819 retained (96.3%).

Repository labels do not separate plate-based single-cell libraries from low-input bulk libraries. For projects registered with a Smart-seq-family protocol, we therefore decided from the GEO Series and Sample records whether one GEO Sample was one cell, a cell population or a library of several barcoded cells, without knowledge of UniScFlow's outcome, and removed the projects whose GEO Samples were cell populations.

Estimate. We applied the proportion of UniScFlow-2024 projects that yielded matrices (1,025 of 1,098, 93.4%) to the other 7,697 absent projects and added the UniScFlow-2024 projects with matrices: $1,025 + 7,697 \times 1,025/1,098 \approx 8,210$, reported as approximately 8,200. The 95% confidence interval is the Wilson interval[16] of this proportion carried through the same formula (8,085–8,312, reported as 8,100–8,300).

#### Supplementary Note 4 | The resource: classification, counting and checks

References. We mapped organisms other than human and mouse with references from Ensembl[17] release 112, Ensembl Genomes[18] release 59 or NCBI RefSeq[19] annotated assemblies, restricted to the gene types of the 10x Genomics references and indexed with STAR 2.7.10b, and xenografts to a combined human–mouse reference. We took the organism of each GEO Sample from its GEO records, else from ENA. For UniScFlow-2025FH, we added eight references in the same way (Egyptian fruit bat, yak, *Clytia hemisphaerica*, *Schmidtea mediterranea* and *Botryllus schlosseri*, and *Pocillopora damicornis*, *Euprymna scolopes* and *Taxus baccata*, used for *P. acuta*, *E. berryi* and *Taxus* × *media*).

Classes of GEO Samples. A GEO Sample that entered mapping and was not complete was classified as a recognized stop, with the reason and next step stated by UniScFlow (deposit defects; Smart-seq3, V(D)J, feature-barcode, 10x Flex and spatial libraries, other platforms, plate or multiplexed deposits and bulk libraries) or as stopped or excluded by a curator who had examined its records and reads, including mapped GEO Samples whose columns were not single cells. A Smart-seq2 well with no usable reads was recorded as an empty well. GEO Samples mapped after a curator, having reviewed the GEO records, set the route, runs, sample map or a barcode-list threshold on the command line (mostly --force-platform smartseq2, when one GEO Sample is one cell) were counted as mapped; the command line of each is in the deposited per-sample provenance (Data availability).

Counting. We counted a GEO Sample registered in two projects (440 GEO Samples) once, in the project that mapped it. The 27 projects whose GEO Samples are all registered under another project as well and mapped there count as projects with matrices. In UniScFlow-2025FH, the 64 mapped GEO Samples registered in two of its projects were counted once, in the BioProject of their SRA runs, and the 4 projects whose GEO Samples are all registered under another project as well and mapped there count as projects with matrices. We excluded the 6,361 Smart-seq3 GEO Samples of one project from the denominators, as we did companion libraries. Cells were the barcodes of the filtered matrix, or the matrix columns for Smart-seq2 GEO Samples processed with STAR and featureCounts.

Organs and assay type. We assigned organs, organ systems and single-cell or single-nucleus assay from the GEO record of each GEO Sample by keyword rules, with manual calls where the rules did not decide (per-sample provenance; Data availability).

#### Supplementary Note 5 | SRAgent–scRecounter on UniScFlow-2024 and the companion-library audit

SRAgent–scRecounter. We ran scRecounter with its own configuration, unchanged except for the STAR references, which were those of the organisms that either scBaseCount release covers. scRecounter retrieved the reads itself, with fastq-dump of the first 1,000,000 spots of one run per experiment chosen by its own subsampling. We used --define true, which stops after the selection of STAR parameters; a project reached the mapping stage when STAR_SAVE_FINAL_PARAMS completed for any of its experiments. In the full pipeline, SRAgent selects the experiments that enter scRecounter; because no experiment was excluded by SRAgent here, these counts represent the maximum the pipeline can reach.

Counting of outcomes. A project whose experiments all stopped was counted with the stage of the experiment that went furthest. Sixteen projects had no experiment to run (no GEO Sample among the 53,944, or no SRA run listed by NCBI) and were counted as not reaching the mapping stage. Projects whose GEO Samples are all registered under another project as well counted as reaching the mapping stage when any of their GEO Samples reached it under that project, as for UniScFlow. For UniScFlow, a project counted as generating count matrices when at least one of its GEO Samples had a matrix (Supplementary Table 2).

Companion-library audit. Companion libraries are sequenced from the same cells as the gene-expression library and often deposited with it, but do not measure gene expression. A library was a companion library according to its deposit record when its sample alias, library name, experiment title or library strategy declared one. For each library, we recorded the type that UniScFlow identified and whether it identified it from the reads or from the deposit record, and determined its type from its reads: V(D)J when they carried immunoglobulin or T-cell receptor constant regions, and otherwise a feature-barcode library when a few barcodes at a fixed position made up most reads, a CRISPR guide library when they also carried the single-guide RNA scaffold or the deposit record declared one (Supplementary Table 1).

#### Supplementary Note 6 | Departures from a standard layout and the fixed settings of the examples

Records. We assigned each GEO Sample with a matrix from the records that UniScFlow wrote for its run (retrieval log, read-role assignment of each run, mapper manifest and command, and Smart-seq2 granularity audit), without repeating any inference.

Standard layout. A standard layout is a 10x Genomics 3′ v3 library whose first file is a barcode read of barcode and UMI length and whose second file is a cDNA read in every run, or a Smart-seq2 library whose GEO Sample is one cell with cDNA reads only. We did not count chemistries other than 3′ v3 or barcode reads longer than barcode and UMI as departures in themselves.

Chemistry and strand. We compared the chemistry that UniScFlow used (5′ when it counted on the reverse strand or chose a 5′ chemistry; otherwise 3′ v2, v3 or v4 or Multiome, by the barcode list) with the chemistry stated in the GEO Sample record or, when that states none, in the GEO Series record. A GEO Sample differed when the records state another chemistry or end, and was not stated when they state none.

Fixed settings. Under the fixed settings, we dumped every run with fasterq-dump --split-files --include-technical and took file _1 as barcode and UMI and file _2 as cDNA, with the 10x Genomics 3′ v3 list (3M-february-2018; CB_UMI_Simple, barcode bases 1–16, UMI 17–28, --soloBarcodeReadLength 0) and the forward strand. For a Smart-seq2 project, we counted each GEO Sample as one cell with STAR and featureCounts; for full-length libraries, the measure was the share of reads assigned to genes. Deposits with a standard layout yielded identical shares of reads under both settings (44–65%).

#### Supplementary Note 7 | Atlas construction and study-specific handling

Study search. The scan of the GEO survey of 22 May 2026 (all submission years) for mouse central nervous system single-cell series with animals of at least 18 months or aging terms, together with the searches of the literature and other repositories, yielded 965 candidate accessions (707 datasets after merging duplicate deposits and companion records). Thirty-six studies in GEO met the inclusion criteria and retained at least 1,000 cells after quality control.

Counting. GeneFull has been the default counting mode of Cell Ranger since version 7.0 and is the mode used for the Allen aging atlas[20]. For droplet samples, cells were the barcodes retained by the STARsolo cell call (default CellRanger2.2 method); each Smart-seq2 well was treated as one cell.

Quality control. We curated sample metadata from primary sources and determined sex from *Xist* and Y-linked counts. Quality thresholds were set for each study from all its cells pooled, without reference to age labels: we removed cells more than five median absolute deviations below the median of the log-transformed UMI or gene counts (floors of 500 UMIs and 200 genes) and capped the mitochondrial fraction at 20% for cells and 5% for nuclei. Smart-seq2 wells required at least 50,000 counts and 500 genes. Four Smart-seq2 samples retained no cells, so the 1,263,643 cells come from 549 of the 553 samples.

Existing resources. We matched samples to scBaseCount (both published releases) through their ENA sample and experiment aliases. Samples of the five studies that had a validated collection in CELLxGENE[21] on 17 October 2026 counted as present in CELLxGENE.

Allen aging atlas. We took the Allen aging atlas as count matrix Mouse_Aging_10Xv3_counts_20241115 and Allen Brain Cell Atlas metadata release 20250131. It was counted with Cell Ranger 6.0.0, with the same reference and the same counting as our atlas[20]. We mapped its subclasses to the cell types of our atlas. For the overall sizes, neurons were excitatory and inhibitory neurons, glia were oligodendrocytes, OPCs, astrocytes and microglia, vascular cells were endothelial cells, pericytes and smooth muscle cells, and lymphocytes were T, B and NK cells. For Fig. 3d, we excluded samples with cell-type enrichment or unknown enrichment and the Allen RFP- or GFP-positive FACS populations, and corrected over the 18 cell types drawn.

Aging analysis: samples. We excluded treated mice, disease models, duplicate deposits, embryonic samples, tissues other than brain or meninges, and samples with conflicting sex or age records or unconfirmed identity. The control animals of intervention studies had received vehicle, sham surgery, a control vector, sedentary housing or isochronic parabiosis, and included reporter, driver and other untreated engineered lines used as controls. When a study sampled several regions, we used, for each cell type, the region with the most samples in the smaller age group. The two partners of an isochronic parabiotic pair were summed into one sample.

Aging analysis: models. Batch was the library chemistry of a sample or, in one study, the processing batch reported by its authors. Voom[22] used sample quality weights when each age group held at least three samples, and the empirical Bayes fit was robust. We omitted sex or batch from the model of a study in which it could not be estimated or left fewer than two residual degrees of freedom. A study did not contribute to a cell type when fewer than 50 genes passed the expression filter, and we tested the genes estimated in at least two studies.

Aging analysis: permutations. Each permutation shuffled the age labels of a study within sex × batch strata, or within sex or without strata when the strata left too few labelings. We retained a permutation only when the number of old samples that retained the label old lay strictly between its smallest and largest possible values and within one of its expected value, so that near-copies of the true labels did not enter the null distribution. In the robustness analysis, we capped each study's share of the fixed-effect weights ($1/SE^2$) at 50%, in the observed data and in every permutation.

Aging analysis: Allen aging atlas. For the Allen aging atlas, we used the libraries with at least 20 cells of a cell type, in cell types with at least three donors of each age group. We analyzed them with limma[23] (voom), with sex and dissection region as covariates and donor as a blocking factor, and adjusted the moderated-$t$ $P$ values by the Benjamini–Hochberg procedure[24].

B cells and macrophages. We embedded B cells and macrophages in the same way. We retained genes detected in at least 10 cells, normalized each cell to 10,000 counts and log-transformed the values. We selected 2,000 highly variable genes, ranked across the studies, excluded the immunoglobulin, mitochondrial and ribosomal-protein genes among them and computed 30 principal components. We then aligned the studies with Harmony[25], built a 15-nearest-neighbor graph and clustered the cells with the Leiden algorithm[26] at resolution 0.6. We tested shares of subtypes and groups per sample by ordinary least squares on the logit share, $\log((k + 0.5)/(n - k + 0.5))$, where $k$ of the $n$ subtyped cells of a sample belong to the subtype or group; for B cells, we also tested each study separately (Supplementary Table 4). The macrophage analysis used the two studies of the B-cell analysis and three studies of the brain parenchyma.

Composition controls. The re-estimations of aging genes used ambient-RNA-corrected counts and retained samples with at least five cells. As a control for the loss of cells, we removed from each sample as many randomly selected cells as the excluded subtypes had contributed to it (ten draws). For macrophages, the excluded subtype was MHC-II-high BAMs.

MHC-II score. The MHC-II score of a cell was the mean log-normalized expression of *H2-Aa*, *H2-Ab1*, *H2-Eb1* and *Cd74*, and a cell was MHC-II-high above the density minimum of the score (Gaussian kernel density; 2.39 in our atlas; 2.28 for the Allen cells of the BAM subclass, scored on counts without ambient-RNA removal). We tested the shares of MHC-II-high cells in samples or libraries with at least five cells: in our atlas with the linear model of the logit share on study and age group, and in the Allen libraries without FACS enrichment (26 young and 23 old; 1,021 cells) with a linear model of the logit share on age group (Supplementary Table 4).

Ambient RNA: correction. We set the expected number of cells of CellBender[27] to the number of annotated cells of the sample, took the corrected counts at the annotated barcodes and capped each corrected count at the original count. Three samples were run with a set number of droplets included (8,000, 12,000 and 60,000).

Ambient RNA: sources. The source of a gene was the cell type with the highest lower 95% Poisson bound of its corrected counts per million, pooled over all units and technologies, so that small cell types were not selected by chance. The source lineages were neurons; the oligodendrocyte lineage; astrocytes, ependymal and choroid-plexus epithelial cells; myeloid cells; lymphocytes; and vascular and meningeal cells.

Ambient RNA: Allen aging genes. The aging genes reported for the Allen aging atlas[20] were those of its subclass-level table and, for non-neuronal types, its supertype-level table, mapped to the cell types of our atlas. A gene was measurable when it had at least 50 raw counts in the single-cell map.

Single-nucleus and single-cell comparison: genes. A gene was expressed when its mean $\log_2(\mathrm{CPM} + 1)$ was at least 1 in either technology (CPM, counts per million). We applied Benjamini–Hochberg correction over the genes of each cell type and, for gene classes, over all classes and cell types. We defined gene classes by gene symbol: mitochondrial (mt-), ribosomal protein (Rpl and Rps), heat shock (Hsp, Dnaja and Dnajb), chemokine (Ccl, Cxcl, Cx3cl1 and Xcl1), cytokine ligands (interleukins, Tnf, interferons, Lif, Osm and Csf1–3), MHC class I (H2-K, H2-D, H2-Q, H2-T, H2-M and B2m), MHC class II (H2-A, H2-E, H2-DM and Cd74), complement (C1q, C1r, C1s, C3 and C4), histone, lncRNA (*Malat1*, *Neat1*, *Meg3*, *Xist*, *Tsix*, *Kcnq1ot1*, *Snhg11*, *Rian* and *Mirg*) and 44 immediate-early genes listed in the code.

Single-nucleus and single-cell comparison: robustness. In the leave-one-laboratory-out analyses, we left out all studies of a laboratory together. The within-study comparison (embryonic choroid plexus) used three single-nucleus and nine single-cell samples at E16.5, covered choroid-plexus epithelial cells, endothelial cells and fibroblasts, and used counts before ambient-RNA removal for both the within-study and the cross-study differences (Supplementary Table 4).

#### Supplementary Note 8 | Software versions

UniScFlow's reported environment used Python 3.10, STAR 2.7.10b and Subread featureCounts 2.1.1.

For the atlas analyses, we used Python 3.10.16 with scanpy[28] 1.10.4, anndata[29] 0.11.3, NumPy[30] 1.26.4, pandas[31] 1.5.3, SciPy[32] 1.15.1 and statsmodels[33] 0.14.4, and R[34] 4.3.0. For annotation, we used cell_type_mapper[35] 1.7.5 (WMB-10X reference release 20240831), leidenalg 0.10.2, scDblFinder[36] 1.14.0 and scvi-tools[37] 1.2.2. We applied the Benjamini–Hochberg correction in R with p.adjust. We generated Figs. 4–6 and Extended Data Figs. 5–9 with matplotlib[38] 3.7.2 in the same environment. For the B-cell and macrophage analyses, we used harmonypy 0.0.9 and python-igraph[39] 0.10.8 through scanpy 1.10.4. For the pseudobulk analyses, we used R 4.3.0 with edgeR[40] 3.42.4 and limma 3.56.2.

For cell-level agreement, we used Python 3.11.16 with SciPy 1.17.1. For the deposit-survey and census-audit summaries, including their Wilson intervals, we used the Python 3.12 standard library. For matrix-level concordance and the scBaseCount coverage, gap-audit and companion-library summaries, we used Python 3.12 with pandas 2.3.3 and SciPy 1.18.1. For Figs. 1–3 and Extended Data Figs. 1–4 and 10, with the exact McNemar test[41], we used Python 3.11.6 with matplotlib 3.10.9, NumPy 2.2.6, pandas 2.2.3 and SciPy 1.14.1.

#### Supplementary Note 9 | Human brain nuclei: studies, donors and analysis details

Studies. The 11 studies, with their technology, brain regions, donors and diagnoses, are listed in Supplementary Table 3. Three studies used nuclei sorted to exclude neurons and oligodendrocyte-lineage cells; two of them, which profiled the occipital and occipitotemporal cortex and the frontal, temporal and occipital cortex, are referred to as the microglia-enriched studies.

Donors. Where no donor identifier was reported, we counted each library as one donor. We set ages recorded only as 90 or older (90+) to 90.

Cell classes. Nuclei without a resolved class were those with an unresolved oligodendrocyte-lineage label and the nuclei of the two microglia-enriched studies shown in light gray in Fig. 5d.

Integrated UMAP. The integrated UMAP in Fig. 5d used scVI on GeneFull counts without ambient-RNA removal (4,000 highly variable genes ranked across batches; 30 latent dimensions; two hidden layers of 128 units; negative binomial likelihood with gene–batch dispersion; 12 batches of study × chemistry), followed by UMAP[42] (30 neighbors; minimum distance, 0.3).

CellBender. We set the expected number of cells to the number of nuclei reported by the depositors for the library, to the number of cells in the UniScFlow filtered matrix (the two microglia-enriched studies) or, for the remaining libraries, to CellBender's own estimate.

Comparison with mouse. In each species, the source of a gene was the class with the highest lower 95% Poisson bound of its corrected counts per million, pooled over the single-nucleus and Multiome units.

Aging analysis: models. We used one region per study and cell type, the region with the most donors. We omitted a covariate (chemistry, then sex) when it could not be estimated or left fewer than two residual degrees of freedom. We retained only permutations whose correlation with the true ages lay within one standard deviation of its expectation, so that near-copies of the true ages did not enter the null distribution.

Aging analysis: donors. The donors without a neurological or psychiatric diagnosis comprised the donors recorded as controls, the young, healthy-aged and super-aged donors of one hippocampal study, the donors without preclinical Alzheimer's disease pathology and the neurotypical cohort of the other hippocampal study. The temporal-cortex study and one microglia-enriched study recorded no diagnoses and were excluded. We considered a donor to be without a diagnosis only when all of that donor’s libraries were recorded as such.

### Supplementary Tables

**Supplementary Table 1.** Test sets: the development and validation panels, the validation GEO Samples with their agreement with the author matrices, and the libraries of the companion-library audit.

**Supplementary Table 2.** Projects and outcomes, summarized. (a) The 6,979 gene-expression projects whose raw data became public in 2024–2025, by route, release year and presence in scBaseCount. (b) UniScFlow-2024: outcomes and GEO Samples by class, by organism, platform, organ system and single cell or single nucleus, and the paired outcomes of UniScFlow and SRAgent–scRecounter. (c) UniScFlow-2025FH: outcomes and GEO Samples by class, by organism, platform and organ system.

**Supplementary Table 3.** Studies of the mouse and human brain atlases (accessions masked in this preprint).

**Supplementary Table 4.** Atlas analyses: cell-type shares compared with the Allen aging atlas, aging analysis by cell type, B-cell and macrophage subtypes with marker sources, tests of subtype shares, tests of ambient-RNA sources in single-cell and single-nucleus studies, per-study ambient-RNA sources in human and mouse, single-nucleus and single-cell marker and state genes with sources, and the within-study comparison.

**Supplementary Table 5.** Gene and gene-set results: aging genes of every cell type after and before ambient-RNA removal, aging pathways with their clusters, the ambient-RNA share of every gene by cell type and technology, the ambient-RNA share of the aging genes reported for the Allen aging atlas, and the single-nucleus and single-cell reference table with its gene-set results.
